# Lateral Habenula Activity Shifts from Fentanyl Taking to Punishment During Self-Administration Under Escalating Shock

**DOI:** 10.64898/2026.12.07.772037

**Authors:** Ari M. Peden-Asarch, Sam A. Sievertsen, Jenna Sanders, Jacqueline Bai, Chao-Yu Lin, Neethi Belur, William B. Nickelson, John F. Neumaier, Kevin R. Coffey

## Abstract

Opioid use despite adverse consequences involves decisions made within a drug-state, yet extinction and reinstatement models test choices made drug-free. We developed a delayed shock paradigm for oral fentanyl self-administration in rats, escalating shock intensity across days, then forced abstinence and a Relapse test. Throughout, we imaged lateral habenula (LHb) neurons with chronic miniscopes, resolving the same neurons across weeks (2,000+ neurons, 8 rats). Rats kept taking fentanyl at moderate shock intensity, suppressed intake abruptly at 0.8 mA, and remained suppressed at Relapse. LHb responses followed the rewarded lever press while punished taking continued and moved to the shock once intake was suppressed. Largely different neurons responded to shock from one session to the next, and within a session the press-responsive and shock-responsive groups shared no neurons. At the trial-start cue, LHb activity carried the most information about whether the rat had pressed on the previous trial. The LHb therefore tracks recent drug taking and its consequences within a fentanyl-induced state, a signal that may inform later decisions.

**Significance statement:** People with opioid use disorder often decide whether to continue using while intoxicated, yet many preclinical models test choices made in a drug-free state. We paired shock-punished oral fentanyl self-administration with chronic miniscope imaging to track lateral habenula (LHb) neurons across sessions as intoxicated rats faced escalating consequences. Rats continued taking fentanyl through mild shock before achieving voluntary abstinence at high shock intensity, which persisted one week later. Alongside this behavioral transition, LHb ensemble and population activity shifted from the rewarded lever press to the shock, while trial-start cue activity encoded whether fentanyl was consumed on the previous trial. Thus, the LHb tracks recent drug-taking actions and escalating consequences, providing an outcome signal that may guide behavioral adjustments.

## Introduction

The opioid crisis continues to devastate communities worldwide, with over 105,000 overdose deaths in the United States in 2023 (Garnett and Miniño 2024), and synthetic opioids, primarily fentanyl, account for the large majority of them (Volkow and Blanco 2021). Thus, since many individuals do not achieve abstinence, understanding the neural mechanisms governing decisions during active drug taking may contribute towards new and more effective interventions.

Traditional animal models of addiction often investigate decisions made during abstinence, focusing on a return to drug seeking as a model for relapse (Pickens et al. 2011; Venniro et al. 2016; Chow et al. 2025; Shalev et al. 2002). Yet, clinical substance use disorders are also characterized by the inability to stop use while under the drug’s influence when decision making is altered (McNally et al. 2023). For instance, after consuming an initial dose and experiencing the drug’s effects, individuals encounter repeated points where they must decide whether to continue use despite awareness of some potential negative consequences while impaired. Moreover, because learning acquired under a drug is retrieved best under that drug, control over intake learned drug-free may be unavailable while the drug is active (Overton 1991). Therefore, the decision to continue during active self-administration is a pragmatic and often overlooked component of addiction to investigate.

Ceasing to self-administer under the risk of punishment involves weighing two outcomes of the same action, the drug reward and the adverse consequence that follows. The lateral habenula (LHb) is well positioned to reflect this computation given that LHb neurons fire when an outcome is worse than expected and decrease in activity when an outcome is better than expected (Matsumoto and Hikosaka 2007, 2009). The LHb relays this information to downstream targets including dopaminergic and serotonergic neurons, which contributes to behavioral flexibility when negative consequences increase (Jhou et al. 2009; Hong et al. 2011; Proulx et al. 2014).

Previous studies on LHb have focused on either reinforcement or noncontingent aversive stimuli, yielding different information. For example, LHb neurons are activated by cues predicting no reward and inhibited by cues predicting reward (Matsumoto and Hikosaka 2007; Hong et al. 2011), and LHb neurons respond to externally imposed aversive stimuli including shock, quinine, and air puff, with most excited and a minority inhibited (Matsumoto and Hikosaka 2009; Wang et al. 2017; Congiu et al. 2019; Shabel et al. 2019). During fentanyl seeking, the LHb is activated by conditioned cues and inhibited during drug consumption (Coffey et al. 2023). Inhibition of the LHb does not overcome punishment in restoring responding, either for food (Jean-Richard-dit-Bressel and McNally 2014) or for cocaine (Zapata et al. 2017), but impacts response latency and impulsive seeking. LHb connectivity with orbitofrontal and insular cortex after punishment tracks persistent drug taking in opposite directions in shock-resistant and shock-sensitive rats (Duan et al. 2022), but this was measured later in a drug-free state. Longitudinal imaging has tracked individual LHb neurons across consecutive days of cue-punishment conditioning and found that the cells responding to the cue were not the same cells from one session to the next (Congiu et al. 2023). No study has followed the same LHb neurons across weeks while an adverse consequence is delivered during active drug consumption.

Calcium imaging allows neuronal activity to be monitored in real time in freely behaving animals. Fiber photometry has excellent temporal resolution, but averaging the activity of many cells obscure divergent activity patterns among subsets of cells (Legaria et al. 2022). Electrophysiological recording can resolve single cells but cannot easily track cells across days (Coffey et al. 2015; Jun et al. 2017; Steinmetz et al. 2021). Miniscopes resolve both problems at once, since chronic calcium imaging resolves the spatial footprint of each recorded neuron in freely behaving animals across multiple sessions (Ghosh et al. 2011; Cai et al. 2016). Since existing processing pipelines struggle with the computational demands of multi-hour recordings, we developed Miniscope Processing Suite (MPS; (Peden-Asarch, Weinstock, et al. 2026)), a scalable pipeline optimized for long-duration sessions and Stars2Cells (S2C; (Peden-Asarch, Honan, et al. 2026)), which adapts astrometric plate solving to this registration problem. Together, these tools let us ask what the same neurons are doing across weeks.

In order to detect and track the activity of individual LHb neurons across multiple days during escalating adverse consequences for fentanyl self-administration, we combined miniscope recordings of LHb neurons in rats with a modification of our oral fentanyl self-administration procedure (Coffey et al. 2023). After the oral fentanyl self-administration was well established, rats were tested in sessions that consisted of a “safe” interval of self-administration, then the remainder of the active lever presses were punished with a delayed foot shock, timed to not interfere with consumption of the fentanyl, which escalated in intensity across sessions. This allowed us to record LHb neuron activity over several sessions in each rat and to investigate LHb activity in association with decision making while tracking position, movement, and ultrasonic vocalizations (USVs) to evaluate affective responses over time. Tracking the same LHb neurons across these sessions, we found that the LHb’s ensemble and population response shifted from the rewarded lever press to the shock as punishment intensity rose. This processing was carried by ensembles that turned over between sessions. Separately, and in every session regardless of punishment intensity, LHb activity during the trial-start cue carried information about whether a rewarded press occurred on the previous trial. The LHb therefore encodes a trace of previous drug-seeking trials. This signal may still shape later decisions as it is carried forward and integrated with other inputs downstream.

## Results

### Oral fentanyl self-administration produces stable baseline responding in both sexes

We trained male (n = 19) and female (n = 14) Long-Evans rats to self-administer liquid fentanyl (70 *μ*g/mL, 0.05 mL/delivery) across 19 sessions, using a saccharin-fade procedure during the first five days (Fig. 1A).

**Figure 1.**
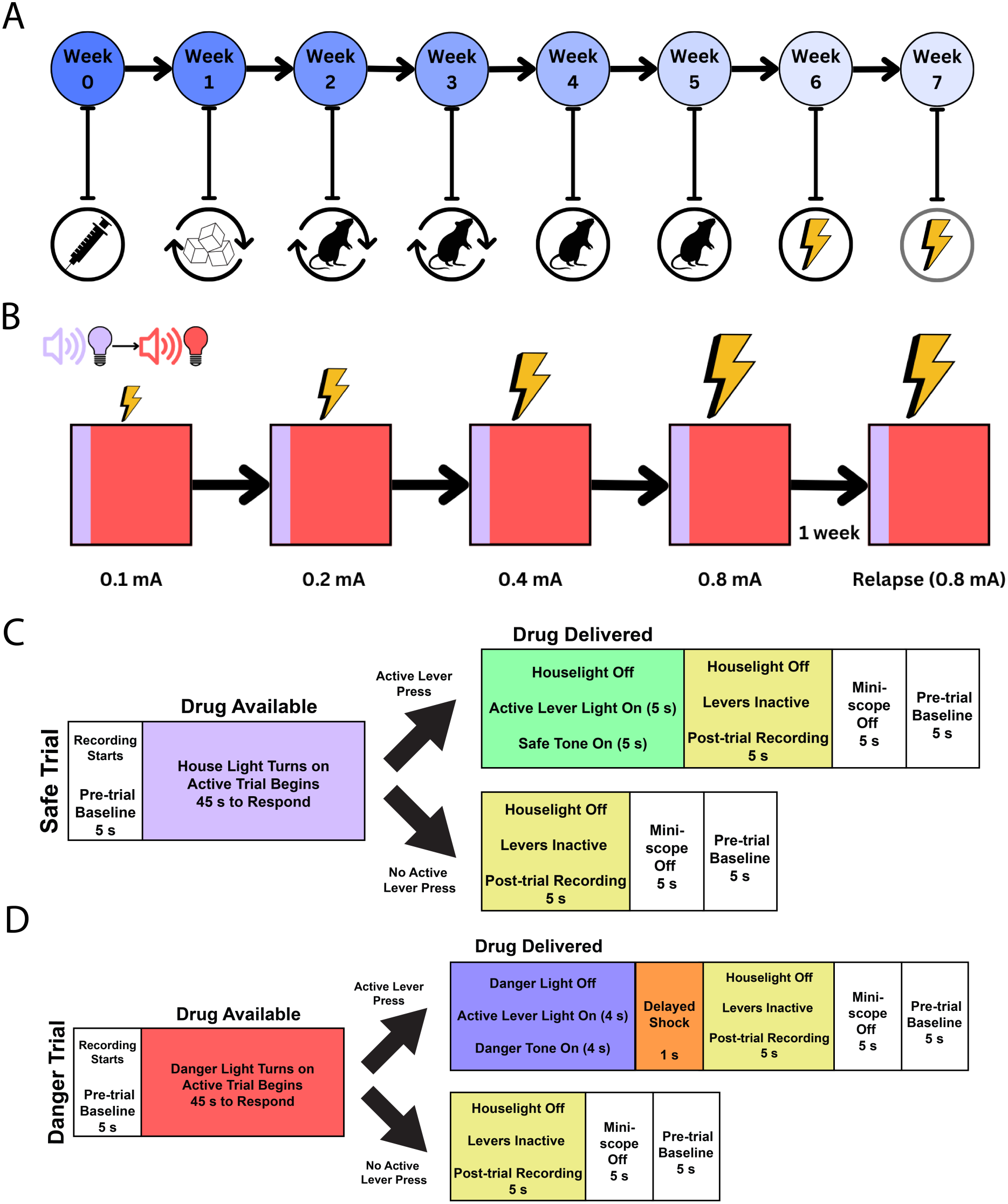
A Delayed-shock paradigm for fentanyl self-administration. (A) Week-level experimental timeline: viral injection (Week 0), saccharin training (Week 1), saccharin fade and acquisition (Weeks 2–5), daily shock escalation (Week 6), and Relapse (Week 7). (B) Trial structure on Safe trials: an active lever press triggers fentanyl delivery with no programmed consequence. (C) Trial structure on Danger trials: an active lever press triggers fentanyl delivery followed 4 s later by a 1 s shock. (D) Within-session structure: 15 Safe loading trials (trials 1–15) precede 165 Danger trials (trials 16–180) at an intensity that escalated across days (0.1, 0.2, 0.4, 0.8 mA), followed one week later by a Relapse at 0.8 mA.

Rewarded lever presses declined early in training before stabilizing during the trial-based phase (Fig. 2A, B). Inactive lever presses remained low throughout (8.3±0.8 vs. 54.0±4.6 active presses; Fig. 2B), demonstrating clear lever discrimination. Reward port head entries declined and then stabilized, and the latency from lever press to head entry did not change (Fig. 2D). At baseline (Days 16–19), rats averaged 25.0±1.7 rewarded lever presses, 98.0±9.1 head entries, and 28.4±6.7s latency. Males and females differed only in weight-normalized intake (t(25)=-3.68, p=0.001), with females consuming 0.30±0.03 mg/kg versus males 0.18±0.02 mg/kg, consistent with our previous fentanyl self-administration study (Coffey et al. 2023).

**Figure 2.**
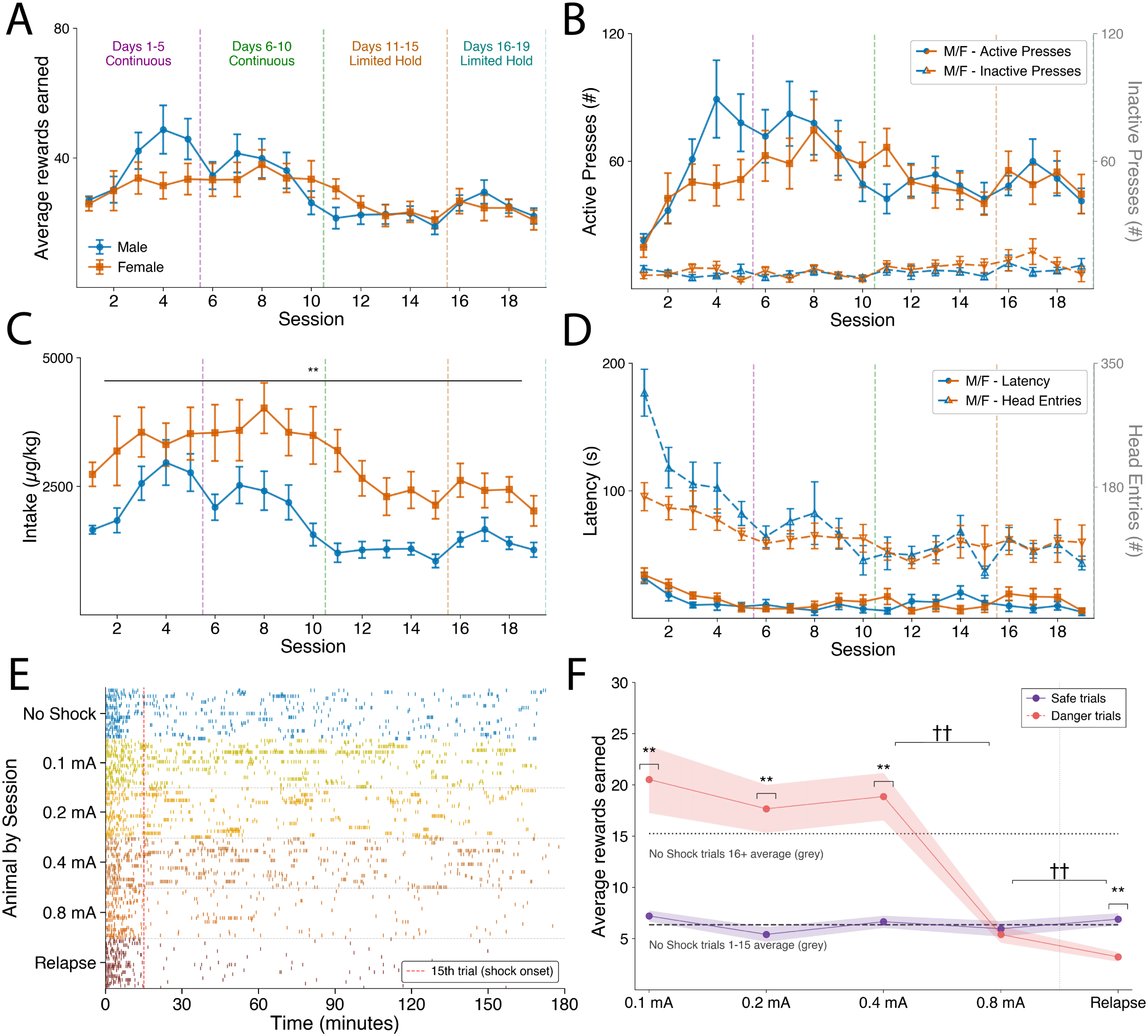
Rats discontinue fentanyl consumption abruptly at high shock intensity. (A) Total rewarded lever presses per session across the 19 days of training. Rewarded pressing varied across training weeks (Friedman test: *χ*^2^(3) = 26.60, p < 0.001). (B) Active (left axis) and inactive (right axis) lever presses per session across training. Active pressing did not vary across training weeks (*χ*^2^(3) = 5.04, p = 0.17) and exceeded inactive pressing throughout (Wilcoxon signed-rank, W = 0, p < 0.001). (C) Weight-normalized fentanyl intake (*μ*g/kg) per session across training. Cumulative intake, quantified as the area under each animal’s intake-by-session curve, was 1.68-fold higher in females (54204.7 ± 4874.2 *μ*g/kg) than in males (32240.3 ± 3172.1 *μ*g/kg; Mann–Whitney U, p = 0.001). (D) Latency to head entry (left axis) and head entries to the reward port (right axis) per session across training. Head entries varied across training weeks (*χ*^2^(3) = 34.60, p < 0.001) and latency did not (*χ*^2^(3) = 3.80, p = 0.28). (E) Rasters of rewarded lever presses, blocked by session (No Shock, 0.1, 0.2, 0.4, 0.8 mA, and Relapse). Each row is one animal and each tick is a rewarded lever press; x-axis, time (min). (F) Average rewards earned per session on Safe trials (trials 1–15; purple at all shocked sessions) and Danger trials (trials 16–180; red at all shocked sessions), across the escalation series and Relapse. Blue horizontal lines indicate mean rewards earned during the No Shock session for the safe period (dashed) and danger period (dotted), shown as references rather than plotted on the x-axis. Asterisks, within-session Safe versus Danger (∗∗ *p* < 0.01); daggers, between-session Danger-trial change (*†† p* < 0.01). Danger-trial decreases were tested by Wilcoxon signed-rank (0.8 mA, W = 11 vs. 0.4 mA and W = 9 vs. No Shock; Relapse, W = 24 vs. 0.8 mA and W = 6 vs. No Shock). Safe-trial responding did not vary across the escalation series (Friedman *χ*^2^(3) = 5.35, p = 0.15). Data are mean ± SEM across animals; n = 33 animals for (A–D) and n = 27 animals for (E, F).

### Rats suppress fentanyl consumption abruptly at high shock intensity

Beginning on week six, we introduced punishment trials. Each session began with 15 “Safe” trials allowing drug loading, followed by 165 “Danger” trials where lever presses resulted in drug delivery followed 4 s later by a 1 s shock (Fig. 1B–C). Shock intensity escalated daily: 0.1 mA (Day 20), 0.2 mA (Day 21), 0.4 mA (Day 22), 0.8 mA (Day 23), with Day 30 serving as a Relapse test (0.8 mA repeated; Relapse) (Fig. 1D). Pharmacokinetic modeling placed the peak in brain fentanyl concentration at 12.2 min (123.2 *μ*g/L·kg), coincident with the opening of the Danger phase at 12.5 min. At Danger period onset, the estimated concentration remained at 58 to 88% of each animal’s own baseline peak, and remained at or above half of that peak for at least 8 min thereafter.

Rewarded lever pressing during the initial Safe period (trials 1 to 15) remained stable across the No Shock, shock escalation, and Relapse sessions (Friedman test: *χ*^2^(5) = 8.32, p = 0.14; Fig. 2F), indicating that punishment did not disrupt initial drug loading. In contrast, rewarded pressing during the Danger period (trials 16 to 180) varied significantly across sessions (*χ*^2^ (5) = 59.89, p < 0.001, n = 25 animals with data in all six sessions; Fig. 2F; cumulative curves in Fig. S1A–E). Danger-period responding remained unchanged from the No Shock session across low and moderate shock intensities (No Shock through 0.4 mA: *χ*^2^(3) = 1.94, p = 0.59), before dropping abruptly at 0.8 mA (5.4 ± 0.8 presses; Wilcoxon signed-rank tests, p < 0.001 vs. 0.4 mA and vs. No Shock). This suppression persisted and deepened during the Relapse test following one week of forced abstinence (3.2 ± 0.5 presses; p = 0.001 vs. 0.8 mA; p < 0.001 vs. No Shock). Reflecting this shift, rats earned more total rewards across the 165 Danger trials than during the 15 Safe trials from 0.1 to 0.4 mA (p < 0.01), matched their Safe-period intake at 0.8 mA (6.0 ± 0.8 Safe presses), and earned fewer total rewards in the Danger period than in the Safe period at Relapse (6.9 ± 0.6 Safe presses, p < 0.01; Fig. 2F).

We next compared rewarded pressing during the loading (0 to 12.5 min) and maintenance (12.5 to 180 min) phases of each test session against the Days 1 to 19 baseline (Mann-Whitney U test; Fig. S1F). Loading-phase responding showed no consistent relationship with shock intensity, whereas maintenance-phase responding remained at baseline from 0.1 to 0.4 mA before dropping by roughly 75% at 0.8 mA and Relapse (both p < 0.001). High-intensity punishment therefore selectively suppressed ongoing maintenance intake without altering initial drug loading.

Locomotor activity did not explain the change in active lever presses during Danger trials, and latency from lever press to reward retrieval was stable across conditions. Danger-trial movement increased across days while Safe-trial movement did not (Fig. S5C).

### Shock shifts the timing of a within-session change from loading to maintenance strategy

Rats respond for fentanyl rapidly at the beginning of the session (loading) and then more slowly for its duration (maintenance) (Fig. 2E). To identify when each rat made this transition, we fit a changepoint model to its trial-by-trial lever presses in each session (Fig. 3A–F). The timing of this shift varied significantly across sessions (permutation test, p = 0.0002; Fig. 3G), following an inverted-U pattern across the shock escalation days (p < 0.0001). Specifically, rats transitioned to slower pressing later in the session during low and moderate shock, peaking at 0.2 mA, before shifting back to earlier at 0.8 mA and Relapse.

**Figure 3.**
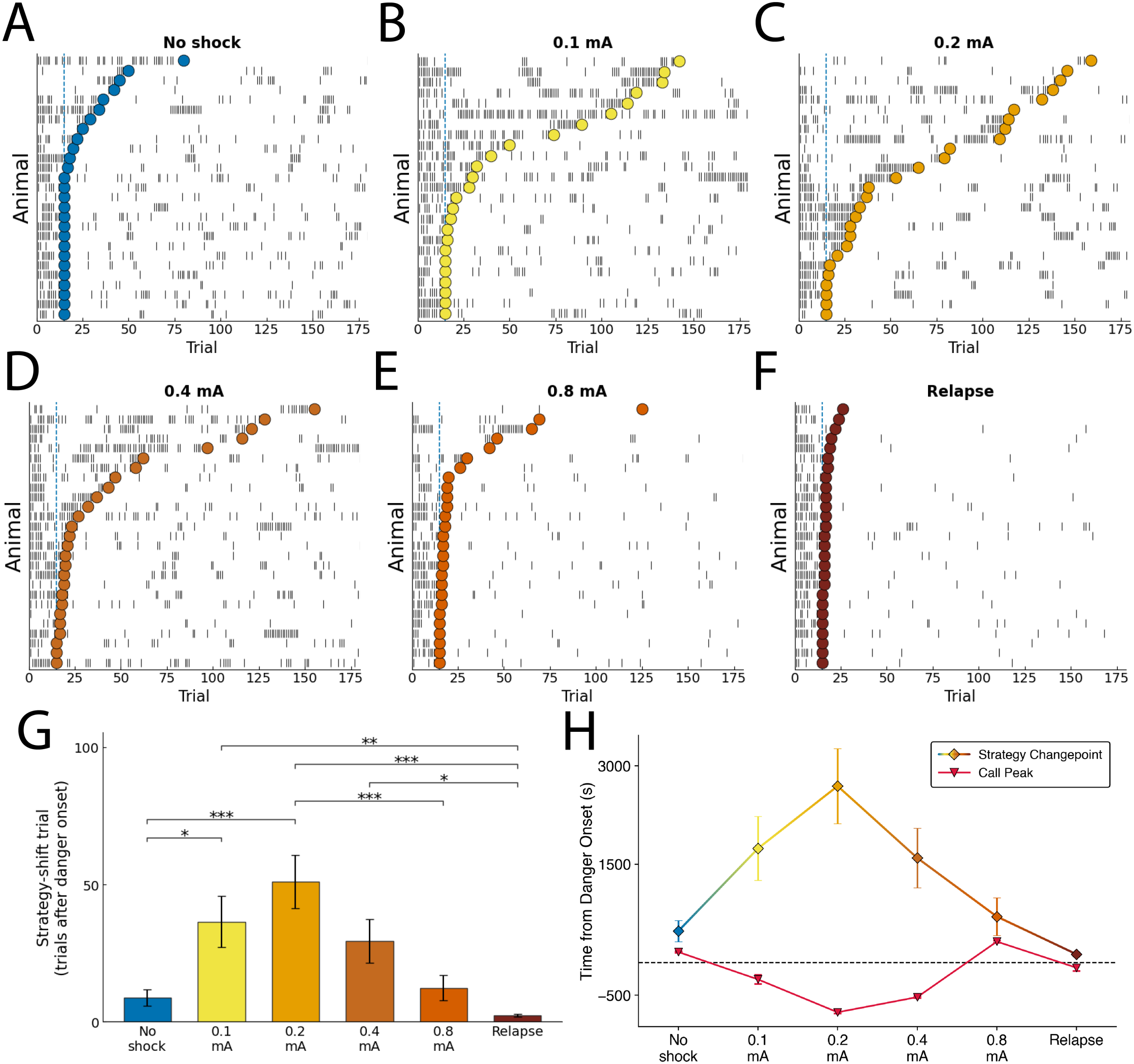
Shock shifts the timing of a within-session change in strategy. (A) Trial-by-trial active-press raster for the No Shock session. Each row is one animal, sorted by strategy shift; black ticks are active presses. Filled circles mark that animal’s changepoint-detected strategy shift, shown for every animal without a significance filter. Blue dashed line, Danger onset (trial 16). (B) The same for 0.1 mA. (C) The same for 0.2 mA. (D) The same for 0.4 mA. (E) The same for 0.8 mA. (F) The same for the Relapse. (G) Mean strategy shift relative to Danger onset, one point per session. Tested by within-subject label permutation. Lever pressing after the shift averaged 14.6% of the pre-shift rate across low intensities and 4.6% across high. Data are mean ± SEM across animals; n = 27 animals, 154 animal-sessions. (H) Timing of the behavioral strategy shift (diamonds, color-graded by session) and of the high-frequency (>35 kHz) call peak (red triangles), each expressed relative to Danger onset (dashed line). Strategy shift values and USV peak detection are mean ± SEM across animals (n = 27 and n = 8 animals respectively).

### Ultrasonic vocalizations track drug loading and shock rather than the strategy shift

To assess affective state during shock-based decision-making, we analyzed ultrasonic vocalizations (USVs) using DeepSqueak (Coffey et al. 2019). Unsupervised clustering identified 9 call types, and the dominant type shifted from Trill calls under No Shock to Long 22-kHz calls at 0.8 mA and Relapse, a sustained low-frequency type associated with negative affective states (Fig. S2A, B). High-frequency calls (>35 kHz, positive affect) dominated the first 15 min of every session, while low-frequency calls (<35 kHz, negative affect) were nearly absent below 0.8 mA (Fig. S2C–E). The 0.4 mA session was the exception, with near-complete suppression of all calling in 8 of 8 animals at an intensity where Danger responding remained at baseline (Wilcoxon signed-rank, *p* = 0.0078, Fig. S2F). Calling returned at 0.8 mA and at Relapse, with high-frequency calls early and low-frequency calls late (Fig. S2G, H). Thus, rats increase high-frequency calls with loading and increase low-frequency calls at shock onset in the 0.8 mA and Relapse sessions, with no change in either aligned to the strategy shift.

### Chronic miniscope imaging and cross-session registration of LHb neurons

We performed chronic miniscope imaging of LHb neurons expressing jGCaMP8f across Days 19, 21, 23, and 30, processing the raw single-photon videos through MPS (Peden-Asarch, Weinstock, et al. 2026). MPS segmented 68 ± 4 neurons per session (range 33–112) across 30 sessions from 8 animals, with yield stable across sessions within each animal (Fig. S3A–B). Sessions averaged 170 ± 5 minutes. Histology confirmed GRIN lens placement over the LHb in all 8 animals (Fig. S3C; Fig. 4A). Figure 4 shows a representative session from MPS preprocessing through footprint extraction to event-aligned traces, and Stars2Cells registration of the same LHb neurons across the 0.8 mA and Relapse sessions (Peden-Asarch, Honan, et al. 2026).

**Figure 4.**
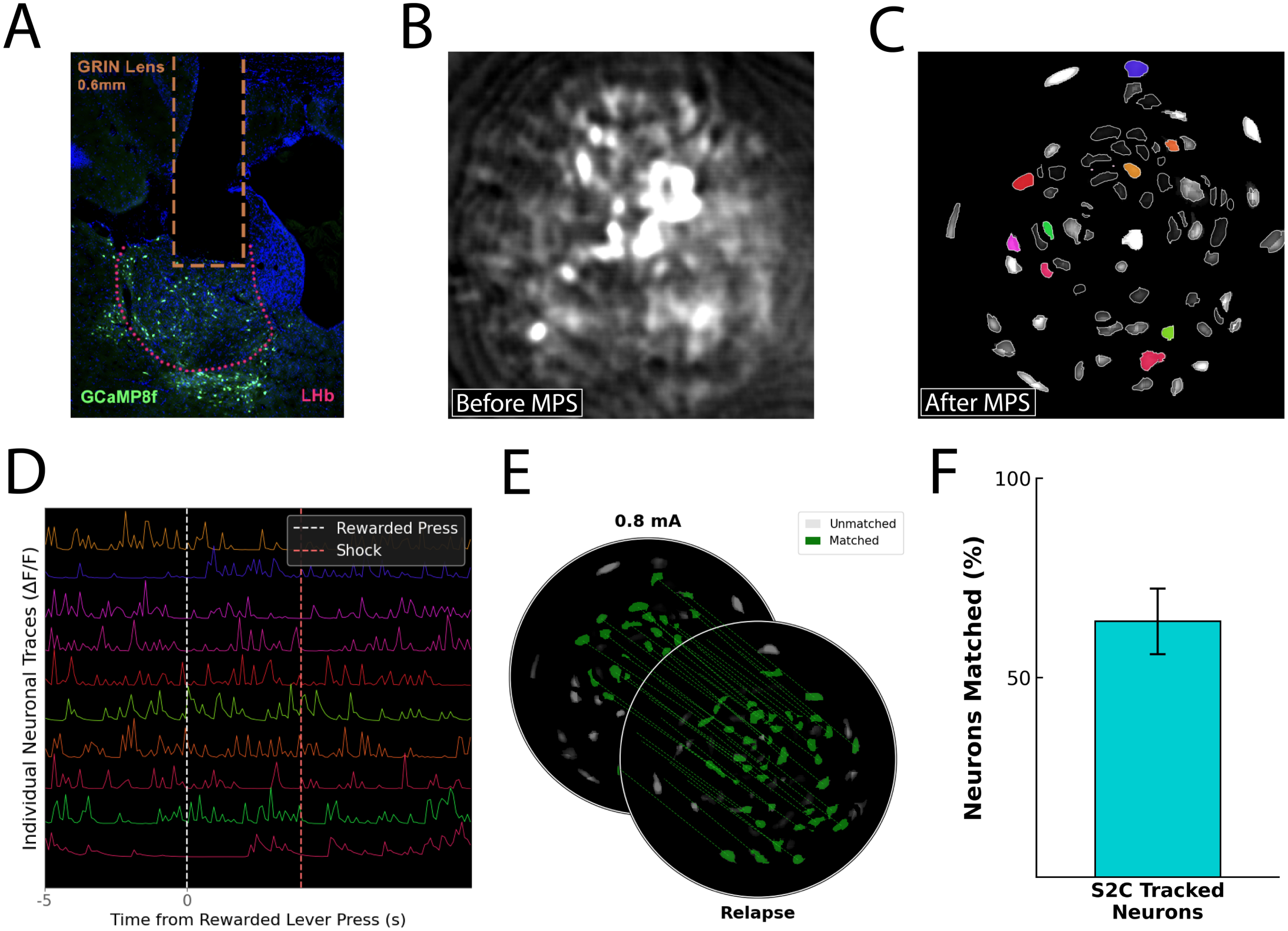
Chronic miniscope imaging and cross-session registration of LHb neurons. (A) Representative histology confirming GRIN-lens placement and GCaMP8f expression in the lateral habenula (LHb). Coronal section showing GCaMP8f (green) with DAPI nuclear counterstain (blue), the LHb boundary outlined in red dashed line and the 0.6 mm GRIN-lens tract overlaid in orange dashed line. (B) Temporal mean projection of a representative LHb field of view after MPS preprocessing and window cropping. (C) Mean-activity spatial footprint map, with every segmented neuron outlined in white and the ten most active neurons filled in color. (D) Baseline-subtracted ΔF/F traces for those ten neurons, aligned to the rewarded lever press (white dashed line), for one representative animal in one session; each trace is colored to match its footprint. (E) Footprint maps from two sessions (top, 0.8 mA; bottom, Relapse) of one representative animal. Neurons cross-registered between the two sessions are filled in green and linked by dashed green connectors; unmatched neurons are gray. (F) Cross-session registration rate over the press- and shock-classified neurons.

### The LHb response flips from the rewarded press to the shock as punishment rises

Across the No Shock session and the Safe period of all shocked sessions, no significant LHb ensembles responded to either the trial-start cue or the rewarded lever press (Fig. S4A–D, H). However, during the Danger period, shock-responsive ensembles emerged in every session, recruiting 25% of recorded neurons at 0.2 mA, 39% at 0.8 mA, and 31% at Relapse (Fig. 5A–D). Because each rat transitioned from loading to maintenance at a different point after Danger onset (Fig. 3), we separated Danger-period activity before and after each animal’s strategy shift. Prior to the shift, no responsive ensembles were detected in any session (Fig. S4E–G, I). Following the shift, an LHb ensemble responded to the rewarded lever press at 0.2 mA, while fentanyl intake remained intact (25% of neurons; Fig. 5E, H), whereas post-shift ensembles responded exclusively to the shock at 0.8 mA and Relapse, while intake was suppressed (37% and 33% of neurons; Fig. 5F–H).

**Figure 5.**
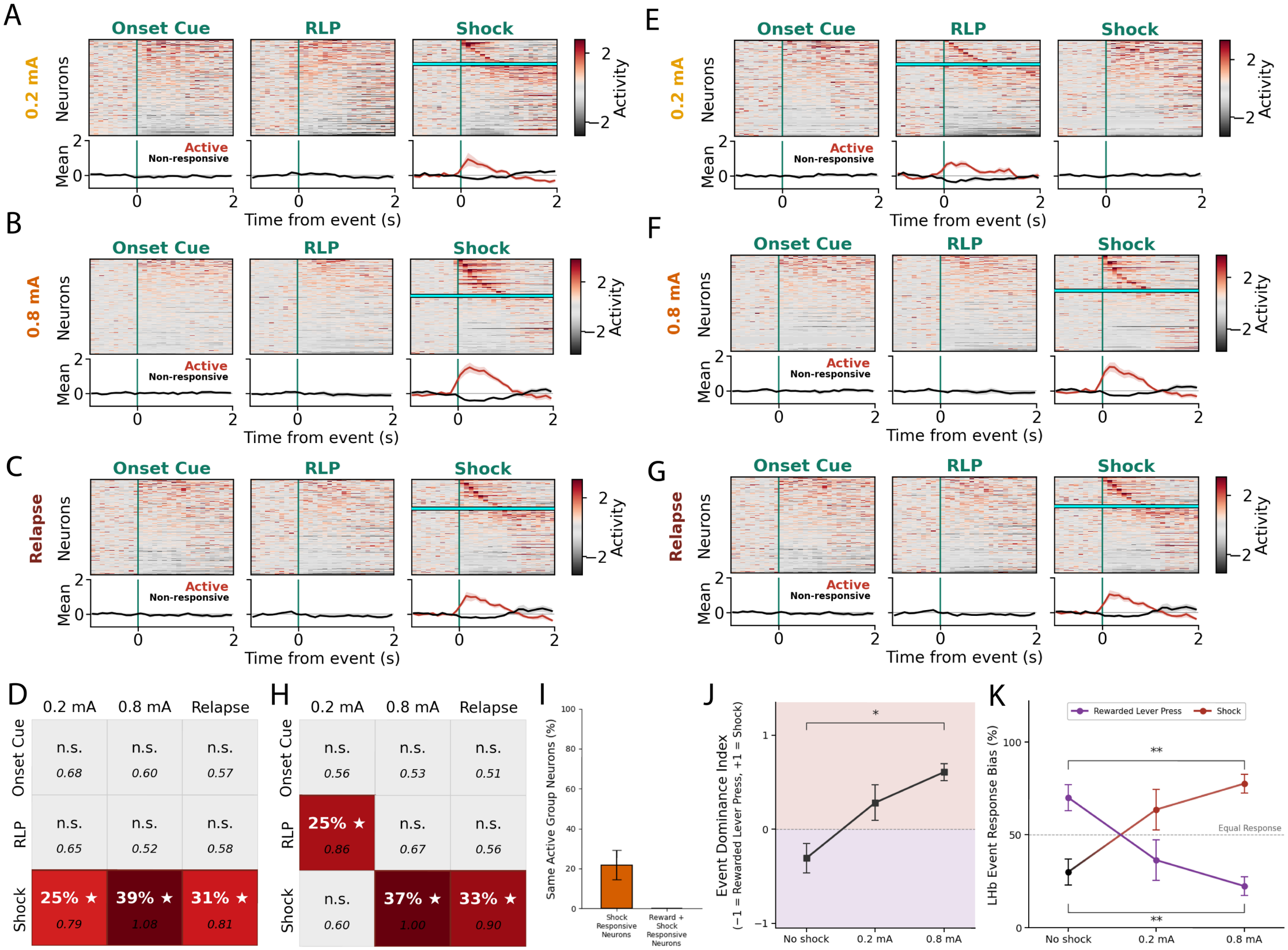
The LHb response flips from the rewarded press to the shock as punishment rises. Panels (A–C) and (E–G) show averaged rewarded trials aligned to the onset cue, the rewarded lever press, and the shock, each as a per-neuron heatmap (top) and the population mean (bottom), with neurons split into responsive and non-responsive groups and the green line marking the event. (A–C) Rewarded trials during the Danger period at 0.2 mA, 0.8 mA, and Relapse. (D) Ensemble recruitment on those trials (percent and peak separation). Rows, event epoch (cue, reward, shock); columns, session (∗ *p* < 0.01). (E–G) Rewarded trials after each animal’s strategy shift at 0.2 mA, 0.8 mA, and Relapse. (H) Ensemble recruitment on those trials, in the same format as (D). (I) Percentage of shock-responsive neurons registered to the following session and neurons responsive to both the rewarded lever press and the shock within a session. (J) Event dominance index per rat, computed from cross-validated displacements of the recorded neurons away from a matched pre-cue control window and running from −1 (movement only at the rewarded lever press) to +1 (only at the shock). The index increased monotonically across the three sessions (No Shock −0.22 ± 0.09; 0.2 mA +0.30 ± 0.18; 0.8 mA +0.54 ± 0.13). Bracket, exact Page trend across the three sessions on rats present in all three (L = 68, ∗∗ *p* < 0.01). (K) Event response bias, each event’s share of the cross-validated separation from control, for the rewarded lever press (purple) and the shock (red); dashed line, equal split. The press share fell across the series (No Shock 70.0±7.0%; 0.2 mA 36.4±10.9%; 0.8 mA 22.4±5.0%), with the shock taking the complementary share. The shock series is black at No Shock, where the window is time-matched with no shock delivered. Brackets, the same Page trend on each series (L = 55, ∗∗ *p* < 0.01). Data are mean ± SEM across animals; n = 8.

Press-responsive and shock-responsive neuronal ensembles did not overlap within any session (Fig. 5I), and the specific neurons responding to shock turned over substantially across days. For example, only 29% of shock-responsive neurons at 0.2 mA also responded to shock at 0.8 mA (Fig. 5I). Lever presses and shocks therefore engaged separate neuronal subsets, with shock-evoked activity carried by a shifting ensemble across sessions, rather than by a stable dedicated ensemble.

Because single-neuron classification can miss subthreshold or oppositely signed activity changes across cells, we also measured whole-population displacements from a pre-cue baseline window (Fig. S6). From these displacements, we computed a per-rat event dominance index ranging from −1 (press-dominated) to +1 (shock-dominated). Across escalating punishment, population activity shifted from press-dominated during No Shock to shock-dominated at 0.8 mA (Page trend test: p = 0.0066, n = 8; Fig. 5J). A complementary event response bias metric, measuring each event’s share of population separation from baseline, showed the same crossover. Press-related activity fell and shock-related activity rose with shock intensity (p = 0.0069, n = 8; Fig. 5K).

### LHb activity at the trial-start cue encodes prior fentanyl seeking

We next asked whether LHb activity during the trial-start cue carries information about drug-seeking on the current, previous, or next trial. Using logistic regression, we decoded whether a rat lever pressed for fentanyl on a given target trial from neuronal activity around that trial’s own start cue (current), the preceding trial’s start cue (previous), or the following trial’s start cue (next) (Fig. 6A, B). Across 27 sessions from 8 animals, decoding exceeded chance for all three alignments (all p < 0.001), but was roughly twice as strong for the following trial’s cue compared to either the current or preceding cue (next vs. current, p < 0.001; next vs. previous, p < 0.001; Fig. 6C). Decoding from a trial’s own cue (+0.112 ± 0.024) was no better than decoding from the preceding trial’s cue (+0.119 ± 0.020), which can only reflect the temporal clustering of takes, indicating that activity at a trial’s own cue adds no forecast of that trial’s outcome. This signal was also evident in the population traces, where LHb activity rose during the start cue of the trial immediately following a fentanyl seeking trial (Fig. 6D). Decoding from the next cue was present at similar strength across all recorded sessions (Fig. 6E). Thus, regardless of punishment intensity, LHb activity during the trial-start cue primarily carries information about whether the rat lever pressed for fentanyl on the previous trial.

**Figure 6.**
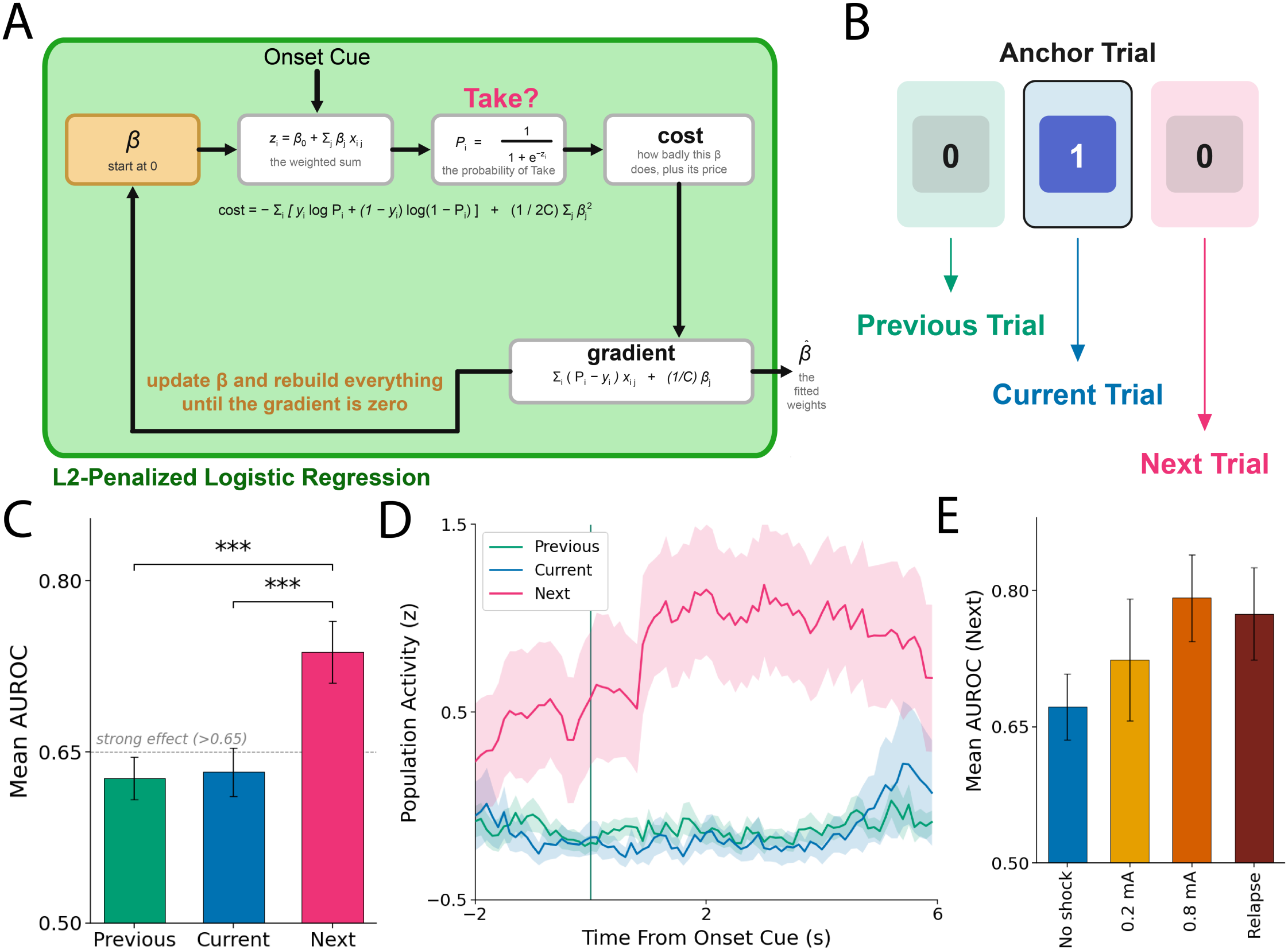
LHb activity at the trial-start cue encodes prior fentanyl seeking. (A) An L2-regularized logistic regression was fit on each neuron’s mean and maximum activity within the window to compute an AUROC per animal-session. (B) For each anchor trial the decoded label is whether the animal lever pressed for fentanyl on that trial, and the features are LHb activity in a window spanning the trial onset cue, taken from either the trial’s own cue (current), the cue of the trial before it (previous), or the cue of the trial after it (next). (C) Decoding exceeded chance for all three alignments (all p < 0.001), but was roughly twice as strong for the following trial’s cue compared to either the current or preceding cue (area above chance, previous +0.119 ± 0.020; current +0.112 ± 0.024; next +0.240 ± 0.026; next vs. current *d* = +0.128, 95% CI [+0.086, +0.170]; next vs. previous *d* = +0.121, 95% CI [+0.085, +0.158]; linear mixed model with random intercepts for animal and animal-session, Holm-corrected, ∗∗∗ *p* < 0.001). (D) Mean traces around the onset cue for the three alignments on one take trial per animal, averaged across animals (band = SEM). Activity at the next trial’s cue is elevated following a take while the same trial’s own cue and the previous cue show little response. (E) Decoding from the next cue within each session (No shock, 0.2 mA, 0.8 mA, Relapse), shown as mean AUROC across the cue window. Bars, mean ± SEM across animals.

## Discussion

Sensitivity to adverse consequences is altered during opioid intoxication and we investigated how this impacts decision making to continue or reduce fentanyl self-administration. We paired a delayed-shock oral fentanyl self-administration task with chronic miniscope imaging of the same LHb neurons across several sessions. We found that escalating shock intensity shifted the transition from rapid (loading) to slower (maintenance) self-administration, with low and moderate intensity shock delaying the change point to extend loading into the danger interval. Higher intensity shock advanced this shift, shortening the loading period and suppressing punished taking. This self-administration strategy was retained after a one week period of abstinence and relapse testing. Affective vocalizations did not change in one direction across the same series, so affective state and fentanyl taking changed independently. LHb activity shifted away from the rewarded lever press and toward the shock as intensity rose, with a similar proportion of neurons responding in each session, including at Relapse a week later, but largely different neurons encoded shock from one session to the next. Finally, LHb activity during the trial-start cue primarily carries information about whether the rat lever pressed for fentanyl on the previous trial.

### Modeling Choice in Response to Adverse Consequences

We modified our previous oral fentanyl self-administration procedure by pairing an unpunished “Safe” loading phase with a signaled “Danger” phase in discrete trials. This allowed us to test how rats regulate fentanyl intake despite adverse consequences while intoxicated (Coffey et al. 2023). Across all test days, rats maintained stable intake during the Safe phase, ensuring pharmacologically active brain fentanyl concentrations when punished trials began. Mild to moderate shocks (0.1 to 0.4 mA) did not curb Danger-phase intake, and the shift from rapid loading to slower maintenance responding came later rather than earlier, peaking at 0.2 mA. This extended rapid responding aligns with prior evidence that mild or moderate stressors can invigorate active drug self-administration (Shaham and Stewart 1994; Miczek and Mutschler 1996; Piazza and Le Moal 1998; Han et al. 2015). Once shock intensity reached 0.8 mA, however, rats dramatically reduced Danger-phase responding, achieving voluntary abstinence from further intake while still loading normally during the Safe phase. This voluntary abstinence persisted and deepened when rats were retested after one week of forced abstinence. Consistent with state-dependent learning (Overton 1991), suppression learned while fentanyl was active remained intact a week later when tested in the same drug state.

### Computational Tools for Multi-Hour Recording and Cross-Session Registration

Tracking LHb activity across our multi-hour self-administration procedure presented two technical challenges for standard analysis pipelines. First, our three-hour sessions generated roughly 100,000 video frames per recording. Because conventional calcium imaging pipelines do not easily scale to recordings of this length, we processed the data with our Miniscope Processing Suite (MPS; (Peden-Asarch, Weinstock, et al. 2026)), which maintained consistent neuron yields across extended sessions. Second, daily remounting of the miniscope introduces shifts and rotations in the field of view, with a third of adjacent-session registrations here rotated by more than 90°. To track individual neurons across weeks, we used Stars2Cells (Peden-Asarch, Honan, et al. 2026), which automatically aligned sessions without manual reorientation and matched the majority of identified neurons across session pairs.

### LHb Ensemble Activity Shifts from Lever Press to Shock Alongside Behavioral Suppression

Recording individual LHb neurons across extended sessions revealed a clear transition from press-aligned to shock-aligned activity as punishment escalated. Notably, discrete event-responsive ensembles emerged only during the Danger period. No significant ensembles formed to either the trial-start cue or the rewarded lever press during the No Shock session or during the unpunished Safe loading period of any session. Coordinated phasic ensembles in the LHb were therefore selectively recruited when fentanyl taking carried the risk of punishment.

These results align well with our prior fiber photometry findings during unshocked oral fentanyl self-administration (Coffey et al. 2023). In that study, bulk LHb calcium activity increased to the conditioned drug cue delivered coincident with the rewarded lever press, matching the timing of the press-aligned activity observed here. Photometry responses to the press and conditioned cue were also stronger during maintenance than during initial loading, consistent with press-responsive ensembles emerging later in the session during the Danger period. Moreover, because fiber photometry captures summed population signals, those earlier recordings agree with our whole-population analyses here, which likewise detected press-related LHb activity during No Shock sessions even when individual neurons did not pass our threshold for phasic ensemble classification.

All significant ensemble activity in the present study occurred during the Danger period, and separating trials around each rat’s transition from loading to maintenance clarified how these responses tracked behavior. No ensembles were detected prior to the strategy shift in any session. Following the shift at 0.2 mA, when rats continued taking fentanyl despite mild punishment, LHb ensembles responded to the rewarded lever press. At 0.8 mA and Relapse, when punishment heavily suppressed intake, post-shift ensembles responded exclusively to the shock. These ensembles turned over substantially in cellular identity across days. Although our procedure cannot distinguish whether the press-aligned response at 0.2 mA reflects drug reward, conditioned cue salience, or relief from a negative state, the overall pattern is straightforward. LHb ensembles track the drug-taking action while punished intake persists and shift to encoding the shock once punishment suppresses responding.

### LHb Activity at the Trial-Start Cue Encodes Prior Fentanyl Seeking

If the LHb directly controlled the trial-by-trial decision to seek fentanyl, its activity at trial onset would strongly predict whether a rat is about to press the lever. Instead, LHb activity during the trial-onset cue primarily carried information about whether the rat had lever pressed for fentanyl on the previous trial (Fig. 6C). Because this signal was already present during No Shock sessions and remained consistent across all shock intensities (Fig. 6E), it tracks recent drug-taking actions independent of punishment. This finding aligns with prior work showing that LHb inhibition does not directly reverse punishment-induced suppression of food or cocaine seeking (Jean-Richard-dit-Bressel and McNally 2014; Zapata et al. 2017). By carrying a trace of recent drug taking into subsequent trials, LHb activity may instead supply outcome history to downstream monoaminergic circuits to support broader adjustments in behavioral strategy over time.

### Ultrasonic Vocalizations Dissociate Affective State from Behavioral Output

Ultrasonic vocalizations (USVs) index positive (>35 kHz) and negative (22-kHz) affective states independently of operant behavior (Brudzynski 2013), allowing us to test whether behavioral and LHb changes simply reflected mounting negative affect across shock escalation (Koob 2021). On low and moderate shock days (0.1–0.4 mA), affective vocalizations did not align with the behavioral strategy shift. Within sessions, high-frequency calls peaked early during Safe loading and subsided near Danger onset, well before rats shifted from loading to maintenance responding (Fig. 3H). Moreover, vocalizations were nearly abolished at 0.4 mA while Danger-phase fentanyl intake remained at baseline (Fig. S2F), and sustained 22-kHz calls emerged only once intake dropped at 0.8 mA and Relapse (Fig. S2G, H). Because affective state changed independently of fentanyl taking across moderate shock intensities, the reorganization of LHb activity cannot be explained by global affective state alone.

### Translational Implications

Many preclinical relapse models test choices made in a drug-free state and with cognitive control intact (Fredriksson et al. 2021; Venniro et al. 2020; Marchant et al. 2013; Pelloux et al. 2007; Pascoli et al. 2023). In contrast, our procedure examines decision making while fentanyl is pharmacologically active, capturing both continued intake despite mild consequences and voluntary abstinence when consequences grow more intense. Clinically, this models the common scenario in which an individual has already consumed an initial dose and must decide while intoxicated whether to continue using despite potential harm. Notably, even when rats achieved voluntary abstinence during signaled Danger trials, they continued taking fentanyl during the unpunished Safe phase of the same sessions. Because suppression depended on the active threat of punishment, this pattern parallels how individuals who curtail use during acute medical, legal, or interpersonal crises often remain vulnerable to relapse once those immediate consequences subside. Studying how other brain regions and LHb inputs contribute to choice in this state may reveal new targets for intervention.

### Limitations

Several limitations should be noted. First, cross-session registration recovers only the subset of neurons visible on multiple days, so claims about the stability of an ensemble apply to that subset and not to the whole LHb. Because unmatched cells were counted as non-overlapping, the reported turnover is an upper bound and we cannot exclude that some of it reflects registration failure rather than a change in which cells respond. Second, because we did not image the 0.1 or 0.4 mA sessions, our recordings at 0.2 and 0.8 mA captured LHb activity before and after behavioral suppression without pinpointing the exact intensity where signaling shifted. Third, the escalation series was run within animals in a fixed ascending order, and prior shock exposure is known to change what a given intensity does (Durand et al. 2022). Finally, we did not measure flinch or jump thresholds, although shock insensitivity in rats has been traced to a failure of instrumental control rather than to blunted aversion (Jean-Richard-dit-Bressel et al. 2019).

### Future Directions

Future studies can build on these findings in several ways. Because every Danger-phase lever press in our task reliably delivered a shock, testing probabilistic punishment could clarify whether LHb activity anticipates upcoming choices when adverse outcomes are uncertain. Circuit-specific manipulations will also be needed to determine whether LHb ensembles, or top-down inputs from regions such as the prefrontal cortex (Warden et al. 2012), are causally required to update punished drug-taking strategies across trials. Finally, it will be informative to examine whether LHb activity reorganizes similarly when voluntary abstinence is driven by positive alternatives, such as social reward (Venniro et al. 2020).

### Conclusions

While under the influence of fentanyl, rats persisted in taking drug through mild punishment before achieving lasting voluntary abstinence at high shock intensity. Alongside this behavioral suppression, LHb ensemble and population activity shifted from the rewarded lever press to the shock and was carried by neuronal subsets that turned over across sessions. Across all conditions, LHb activity during the trial-start cue also encoded whether the rat had lever pressed for fentanyl on the previous trial. Together, these findings demonstrate that the LHb tracks recent drug seeking actions and their escalating consequences, providing an outcome signal that may guide downstream circuits as behavioral strategies shift.

## Methods

### Animals and housing

For all experiments, 8-week-old male and female Long-Evans rats were bred in-house. Rats were dual-housed in a temperature and humidity-controlled room on a 10:14 dark-light cycle and acclimated to the facility for ~1 week before beginning experimental procedures at 9-10 weeks old. Food and water were available ad-lib throughout the experiment (weight range: 250-450g). Experimental procedures were approved by the University of Washington Institutional Animal Care and Use Committee.

### Oral Fentanyl Self-Administration

We modified our previously published procedure (Coffey et al. 2023) as follows. Male (n = 19) and female (n = 14) rats were first trained to self-administer 0.1% saccharin solution alone in a 1-h session under the same lever-press contingency that would later deliver oral fentanyl. Of these, 6 were run in an earlier pilot cohort that did not include the delayed shock paradigm and contributed to acquisition and baseline measures only, so the escalation, Danger-phase, and Relapse analyses used the remaining 27 animals. After this initial training day, rats responded for liquid fentanyl (70 *μ*g/mL in H_2_O, 0.05 mL/delivery) five days per week in 3-hour sessions in standard operant chambers (Med Associates) equipped with two levers, reward delivery port, white stimulus light, house light, and tone generator. Fentanyl was paired with a descending saccharin gradient (0.1%, 0.08%, 0.06%, 0.04%, 0.02%) with a 70 *μ*g/mL fentanyl dose present from Day 1 to Day 5. Including the saccharin fade, from Days 1-10 the animals underwent a standard fixed-ratio (FR-1) self-administration where each active lever press resulted in: (1) 0.05 mL fentanyl delivery, (2) white stimulus light illumination over the lever light (10 s), (3) 4-kHz tone presentation (10 s), and (4) house light extinction (10 s). A 10 s timeout was imposed during the CS presentation. Inactive lever presses were recorded. Sessions terminated after 3 hours. For Days 11–19, sessions transitioned to a trial-based structure with 180 total trials per session. For days 11–15, the trial window was increased from 10 s to 15 s, and then to 20 s thereafter to accommodate miniscope operation (5 s pre-trial and 5 s post-trial), allowing the LED to be switched off during the timeout while still capturing activity immediately before and after each trial.

For each rewarded lever press, the dose in micrograms per kilogram was calculated as fentanyl concentration (70 *μ*g/mL) multiplied by infusion volume (0.05 mL) and divided by the animal’s body weight in kilograms. Whole-brain fentanyl concentration over time was then estimated using the same two-compartment model applied to this oral fentanyl paradigm (Coffey et al. 2023) based on Pan et al. (1991). Briefly, each infusion contributed a bi-exponential term with a fast distribution component and a slower elimination component, parameterized by a transfer constant k, an apparent brain volume v, and rate constants *α* and *β*. In practice, this was implemented as a convolution of the infusion times with a kernel proportional to exp(-*α* · Δt) − exp(−*β* · Δt), where Δt is the time since each prior infusion. Concentrations were evaluated on a dense temporal grid spanning the full 180-minute session for each animal. Each delivery contributed 70 *μ*g/mL × 0.05 mL scaled by that animal’s body weight, and each animal’s baseline reference curve was taken as the mean of its Days 16–19 trajectories, so that concentrations in later sessions could be expressed as a percentage of that animal’s own stable-baseline peak. The population-average Days 16–19 trajectory was used to identify the characteristic peak in brain fentanyl concentration. We defined the loading phase as the period from session start until the time of this peak (approximately the early part of the session) and the maintenance phase as the remainder of the session. For each animal, we counted how many rewarded lever presses occurred during the loading vs maintenance windows by assigning each press to the appropriate phase based on its timestamp relative to the model-derived peak. These counts were used to summarize how animals distributed their intake between loading and maintenance under baseline conditions and to compare press rates across different shock days. To relate this pharmacokinetic structure to the trial-based paradigm, we also estimated the typical time at which the 15th trial ended (the end of the “Safe” block) by scanning the event logs for trial-end codes and extracting the timestamp of the 15th trial across the Danger sessions. The average of these times, 12.5 ± 1.6 min (mean ± SD), provided an empirical boundary between the Safe and Danger periods within sessions. For each animal and session, we then computed Safe and Danger phase press counts: presses occurring before this average 15th-trial boundary (early/Safe window) and presses occurring after it (late/shock window).

Pharmacokinetic modeling of the operant response patterns revealed two distinct rates of self-administration within each session, a rapid early rate followed by a slower sustained rate, which likely correspond to achieving and then maintaining a preferred brain concentration of drug (loading and maintenance, respectively). This pattern is consistent with other oral fentanyl self-administration studies (Coffey et al. 2023). Thus, given that we are interested in the decision to continue use despite adverse consequences, then this shift in strategy from loading to maintenance supplies a key time point to investigate and define our drug loading period. Thus, beginning on Day 20, sessions included two distinct phases. Safe loading (trials 1–15), was identical to the training phase, allowing drug loading to achieve preferred brain concentrations (Fig. 1B). Additionally, since different LHb neurons have been shown to encode both drug value and shock, then the ability to resolve both signals requires placing the shock outside the window of active drug consumption. During the Danger phase (trials 16–180), each drug delivery was followed by a 4 s delay and then a 1 s shock delivered through the grid floor (Fig. 1C). During the Danger phase, the houselight was switched from white to green and repositioned to signal that lever pressing would result in shock delivery, and the lever-associated cue light no longer illuminated upon an active press and a higher tone (+1 kHz) was emitted, ensuring animals could discriminate Danger trials from Safe trials via altered cue structure. Animals could complete all total trials per session. Shock escalation schedule: Day 20 (0.1 mA), Day 21 (0.2 mA), Day 22 (0.4 mA), Day 23 (0.8 mA), Day 30 (0.8 mA, Relapse). After completing the Danger sessions, animals underwent one week of forced abstinence and were then returned to the operant chamber on Day 30, where the full trial structure was reinstated exactly as before, with drug still available to assess Relapse-like responding. Each trial spanned from the active lever press to the end of the inter-trial interval (20 s post-shock or post-timeout). Miniscope recordings occurred on Days 19, 21, 23, and 30 to capture baseline, early negative consequence, strong suppression, and Relapse states while preserving equipment integrity. Behavioral metrics: Total rewarded lever presses, head entries, latency (lever press to head entry), active/inactive lever presses, estimated fentanyl intake (*μ*g/kg based on body weight and rewarded lever presses count) were recorded.

### Ultrasonic Vocalization Recording & Analysis

We recorded USVs during normal and shocked oral fentanyl self-administration sessions using MEMS ultrasonic microphones (M500-384; Pettersson Elektronik). Microphones were inserted through a small port in the chamber wall and housed within a Plexiglas sleeve surrounded by sound-dampening foam to minimize external acoustic contamination. Audio acquisition began at session start and continued for 80 minutes. Signals were digitized at 250 kHz (16-bit) using SASLab Lite (Avisoft Bioacoustics) and saved for offline analysis.

USVs were detected automatically using DeepSqueak v3 (Coffey et al. 2019) with a frequency passband of 18-95 kHz. All automatically detected calls were subsequently reviewed by experimenters blind to behavioral conditions to remove false positives and adjust call boundaries when necessary. Following preprocessing, each call was parameterized using a hybrid feature-extraction approach combining (1) variational autoencoder (VAE) embeddings capturing high-dimensional spectrotemporal structure (Goffinet et al. 2021), and (2) traditional contour-based acoustic features including duration, start and end frequency, peak frequency, bandwidth, and frequency-modulation statistics (Coffey et al. 2019). Feature sets were concatenated, z-normalized, and subjected to iterative K-means clustering (K = 1-100). The optimal cluster count (K = 9) was determined using the elbow method applied to within-cluster sum-of-squares. Cluster identities were assigned descriptive labels post-hoc based on characteristic contour shapes.

For affective classification, calls were separated into positive-affect “50-kHz-range” calls and negative-affect “22-kHz-range” calls based on the principal frequency threshold of 35 kHz, following established affective-state literature (Brudzynski 2013). USV production was aligned to behavioral structure by synchronizing audio timestamps with event logs from the operant system. For cluster-level analyses, per-epoch call counts were normalized to call rate (calls/minute) to account for differences in epoch duration. Cluster distributions and affective call proportions were visualized in low-dimensional acoustic space using UMAP embeddings (McInnes et al. 2020), enabling visualization of call-type segregation and session-dependent shifts in repertoire structure.

To compare USV call timing with behavioral strategy timing within animals, each animal-session was assigned a Danger onset equal to the start time of its own trial 16, read from that session’s event record rather than from an assumed trial pacing. High-frequency calls were defined as those exceeding 35 kHz principal frequency, matching the classification used for the session curves. For each animal-session we computed the median high-frequency call time and subtracted that animal’s onset, yielding a signed latency in which negative values precede Danger onset. An empirical median was used rather than a smoothed peak so that the estimate carries no kernel or bandwidth choice and remains defined for animals contributing few calls. Animal-sessions with fewer than five high-frequency calls were excluded, leaving 29 animal-sessions from 8 rats. The strategy shift for the same animal-session was converted to seconds by reading the start time of the first post-shift trial, and was referenced to the same onset. Because both quantities were then available for the same animals, they were compared with a two-sided Wilcoxon signed-rank test. The 0.4 mA session contributed a single animal, since vocal suppression at that current left no other animal above the call threshold, and it is reported without an error term.

### Changepoint detection of within-session strategy shifts

Within-session transitions in the self-administration strategy were identified by fitting a Bernoulli changepoint model to each animal’s trial-by-trial active-press train. For each animal-session, the model returned a maximum-likelihood shift trial together with a permutation-based confidence for that detection. Confidence was recorded as a measure of how well resolved each shift was and all animal-sessions were retained. Shift latency was expressed as trials elapsed after Danger onset (trial 16), and retained pressing was expressed as the post-shift press rate as a percentage of the pre-shift rate. Session-level differences in shift latency were tested by within-subject label permutation. Shift latency was not expected to change in one direction across the escalation series, since it should rise while pressing is preserved and fall once pressing collapses. A monotone rank correlation is attenuated on such a curve because its rising and falling limbs cancel. Shape was therefore tested directly on the escalation series (Relapse excluded) by evaluating the sign of both boundary slopes and the location of the interior turning point. Within-subject deltas were computed by referencing each animal’s shift trial to its own No Shock session and corrected across intensities using the Benjamini-Hochberg procedure (Benjamini and Hochberg 1995). Retained pressing was tested with a single planned contrast between low-current sessions (No Shock, 0.1, 0.2, 0.4 mA) and high-current sessions (0.8 mA, Relapse) using a sign-flip permutation. Independence of the two axes was assessed by Spearman correlation between each animal’s shock-driven change in shift timing and its change in retained pressing.

For the comparison against vocalization timing, each animal’s shift trial was converted to seconds using that animal’s own trial start timestamps and expressed relative to the start of its first Danger trial, so that the between-animal jitter in when Danger onset occurred in absolute session time (median 781 s; range of session medians 768–798 s) was removed rather than absorbed into the between-session contrast. Shift latencies in seconds are reported as mean ± SEM across animals. High-frequency call peaks were obtained from the distribution of >35 kHz call onsets, pooled across animals within each session and binned at 60 s. Local maxima of the raw histogram were identified with `scipy.signal.find_peaks`, retaining maxima whose topographic prominence was at least 15% of that session’s maximum bin count. The histogram was zero-padded at both ends so that first- and last-bin maxima were detectable. Maxima separated by ≤200 s were merged to their mean position. Where three or more merged maxima remained, the earliest and latest were discarded, and the latest remaining maximum was taken as that session’s call peak. Peak support was defined as the width at half prominence (`scipy.signal.peak_widths`, `rel_height` = 0.5). The error on each peak is the standard error, across the animals contributing calls within that support (*n* = 2–5), of each animal’s mean call time referenced to its own Danger onset.

### Pose Estimation and Kinematic Analysis

Behavioral videos were manually annotated using a custom-built Python graphical interface (Python 3.10, OpenCV 4.8 (Bradski 2000), Tkinter) designed for pose annotation. A custom annotation interface was used to ensure precise control over keypoint definitions, consistent rat-centered cropping in low-light operant chambers, tight alignment with trial structure, and curated sampling of behaviorally relevant frames (e.g., stretch-attend, approach, withholding). For each video frame, seven anatomical keypoints were labeled: head center, body center, tail, front right paw, front left paw, left back paw, and right back paw (Fig. S5A). The annotation tool provided frame-by-frame navigation, drag-and-drop point placement, interpolation between labeled frames, and quality control features including frame-by-frame review and correction capabilities. Annotations were exported in YOLO pose format, with each labeled frame producing: (1) a cropped image containing the rat, and (2) a corresponding text file specifying normalized bounding box coordinates (x_center, y_center, width, height) and keypoint positions (x, y, visibility) for all seven anatomical landmarks. Pose estimation models were trained using the YOLOv8n-pose architecture (Jocher et al. 2023) initialized from pretrained COCO-pose weights (Lin et al. 2014). The training dataset was split 80/20 into training and validation sets. Models were trained for 5 epochs with early stopping (patience = 3 epochs) using the following hyperparameters: image size = 640 × 640 pixels, batch size = 16, learning rate = 0.001 (with cosine decay), augmentation enabled (rotation ±10°, translation ±10%, scale ±10%). Model performance was evaluated using mean average precision at IoU thresholds of 0.5 (mAP50) and 0.5:0.95 (mAP50-95) for both bounding box and keypoint detection. Final model selection was based on validation set mAP50-95 for keypoints. The best-performing model achieved mAP50 = 0.9942 and mAP50-95 = 0.7657 on the held-out validation set. Trained models were applied to all behavioral videos to generate frame-by-frame predictions of the seven keypoints (Fig. S5B). For each detection, the model returned (x, y) coordinates and confidence scores (0-1) for each keypoint. Predictions were retained only if: (1) detection confidence exceeded 0.5 for the bounding box, and (2) all seven keypoint confidence scores exceeded 0.5.

Trial-level movement features were extracted from tracked keypoint trajectories aligned to behavioral event timestamps from the operant system. To test whether gross motor output changed across the imaged sessions, we computed a session-level locomotion measure independent of trial structure. For each trial, locomotion was defined as the path length of the body-center keypoint, the sum of frame-to-frame Euclidean displacements over the trial’s retained frames (pixels; chamber and camera geometry were held constant across the compared sessions, so pixel units are directly comparable across them), and trials were grouped as Safe or Danger within each session (Fig. S5C).

### Surgical Preparation and Chronic Miniscope Imaging

Fourteen days before behavior, rats (n = 4 males, n = 4 females) were anesthetized with 1-3% isoflurane, placed in a custom robotic stereotaxic instrument (Coffey et al. 2013). The skull leveled to bregma-lambda within ±0.05 mm. Small craniotomy made above right LHb. Animals received 1000-nL injection of AAV1-EF1*α*-jGCaMP8f-WPRE (Addgene #176756) at 100 nL/min via 33-gauge needle (NF33BV-2, WPI). Coordinates: AP −3.65 mm, ML +0.85 mm, DV −5.2 mm for males; females scaled × 0.95. After 10-min diffusion, the needle was withdrawn. GRIN lens (0.6 mm diameter, 6.3 mm length; GRINtech) lowered to DV −4.8 mm (males; scaled for females), secured with jeweler’s screws, cyanoacrylate, and dental acrylic (Parkell C&B Metabond). Animals received meloxicam (2.5 mg/kg s.c.) post-operatively and monitored ≥3 days.

Beginning Day 19 and continuing Days 21, 23, 30, calcium imaging conducted using Miniscope V4 (Aharoni and Hoogland 2019). Prior to Day 19, animals underwent a dedicated habituation session in which they were connected to the miniscope and allowed to freely explore the chamber, ensuring acclimation to the head-mounted setup and minimizing handling- or equipment-related novelty during imaging days. Miniscope connected via lightweight coaxial cable to data acquisition system (Miniscope DAQ v3.2); video streams saved as .avi with synchronized behavioral timestamps. Custom system for cable protection was used with: (1) strain-relief epoxy at baseplate-cable interface, (2) flexible wire cage surrounding coaxial cable from headstage to commutator. Essential for recordings during high-motion and aversive-stimulation sessions.

### Histology

Upon experiment completion, animals were anesthetized (phenytoin/pentobarbital, 100 mg/kg i.p.), transcardially perfused with ice-cold PBS then 4% paraformaldehyde. Brains were post-fixed (24 h, 4°C, 4% PFA), processed using iDISCO+ protocol (Renier et al. 2014). Serial methanol dehydration (20%, 40%, 60%, 80%, 100%, 100%; 1 h each, RT), permeabilization (5% H_2_O_2_ in 100% methanol, overnight, RT), rehydration (100%, 80%, 60%, 40%, 20% methanol in PBS-T; 1 h each, RT). Samples incubated in 20% DMSO/0.3M glycine/0.2% Triton X-100/PBS (2 days, 37°C), blocked (10% DMSO/6% donkey serum/0.2% Triton X-100/PBS, 2-3 days, 37°C). Primary antibody: chicken anti-GFP (Aves Labs #GFP-1020; 1:750 in 5% DMSO/3% donkey serum/0.2% Tween-20/PBS with 10 *μ*g/mL heparin, 7 days, 37°C), washed 3 × 24 h in 0.2% Tween-20/PBS with 10 *μ*g/mL heparin (37°C). Secondary antibody: goat anti-chicken Alexa Fluor 647 (ThermoFisher #A-21449; 1:500, 7 days, 37°C), washed 3×24 h. Final clearing: methanol dehydration (20%, 40%, 60%, 80%, 100%, 100%; 1 h each), equilibration (67% dichloromethane/33% methanol, 3 h, RT), DCM washes (2 × 15 min), immersion in dibenzyl ether (Sigma #108014, 2-3 days, RT).

Whole-brain clearing was performed using the SmartBatch+ system (LifeCanvas Technologies). Briefly, fixed brain tissue blocks (~1 cm^3^, centered on the lateral habenula) were processed using the SHIELD protocol (stabilization under harsh conditions via intramolecular epoxide linkages) to preserve tissue architecture and fluorescence (Park et al. 2018). Samples were then cleared for 6 days using standard SmartBatch+ reagents and protocols (LifeCanvas Technologies n.d.), followed by optical refractive index matching with EasyIndex (LifeCanvas Technologies; #EI-500). Cleared brains were imaged on an Ultramicroscope II large-format upright light-sheet microscope (Miltenyi Biotec), and volumetric reconstructions were generated in Fiji (ImageJ). The GRIN lens tract in each brain included in the analysis was manually localized in three dimensions via visual inspection and registered to the rat brain atlas (Paxinos and Watson 2014).

### Miniscope Processing Suite (MPS) pipeline

All calcium imaging data were processed with the Miniscope Processing Suite (MPS; (Peden-Asarch, Weinstock, et al. 2026)), which performs background subtraction, denoising, rigid motion correction, automated removal of corrupted frames, NNDSVD and watershed initialization, and CNMF source extraction with AR-2 deconvolution and localized LASSO spatial refinement. Parameters were held consistent across animals and are listed in full in Table S1. Final components were retained at minimum size 10 px, SNR > 2.0, and spatial-temporal correlation > 0.8, then manually inspected in the MPS Data Explorer. Components were excluded for vascular morphology, footprints outside the field of view, and/or non-stationary baselines with step-wise fluorescence increases inconsistent with calcium transients.

### Cross-session registration with Stars2Cells

To track the same LHb neurons across days, spatial footprints from different sessions of the same animal were registered with Stars2Cells (S2C) (Peden-Asarch, Honan, et al. 2026). For each within-animal session pair, S2C estimated a global rigid transform (rotation and translation, with scale optionally permitted) between the two sessions’ neurons by RANSAC, fitting the transform on correspondences between local groups of neurons rather than on individual centroids, which is robust to neurons that appear on only one day. Neurons were matched one-to-one across the two sessions by optimal (Hungarian) assignment on their aligned centroid distances, and a pair was counted as the same neuron only when the residual between the assigned centroids fell within 20 pixels, about one cell radius. Across the full segmented populations, S2C matched 373 of 529 neurons from 0.2 to 0.8 mA (70.5%), 222 of 436 from 0.2 mA to Relapse (50.9%), and 298 of 449 from 0.8 mA to Relapse (66.4%). Because our cross-day responsiveness analysis concerned only the press- and shock-classified neurons, we report the tracking rates over that labeled subset: S2C tracked 153 of 190 neurons from 0.2 to 0.8 mA (80.5%), 109 of 190 from 0.2 mA to Relapse (57.4%), and 138 of 253 from 0.8 mA to Relapse (54.5%) (Fig. 4F). The within-animal session pairs were related by rigid transforms at fixed unit scale, with rotations spanning near-zero to nearly 180°; the large rotations reflect inverted miniscope re-mounts between sessions (5 of 15 adjacent-session registrations exceeded 90°), which S2C recovered automatically by RANSAC and registered across without manual reorientation.

### Calcium Signal Quantification and Trial-Aligned Analysis

For calcium imaging analyses, n = 8 animals were recorded across Days 19, 21, 23, and 30, giving 32 animal-sessions, of which 2 were unrecoverable owing to line-splitting artifact and were excluded, leaving 30 sessions that yielded 68±4 neurons per session (mean±SEM; median 68, range: 33–112) and 2,027 neuron-sessions in total. Transients were detected using conservative thresholds (baseline + 3.5 SD, prominence 2.5 SD, minimum distance 10 frames / 1.0 s at 10 Hz). Within a session a neuron keeps one identity, so the cue, reward, and shock labels for a given neuron already refer to the same neuron and no registration is needed. Thus, for each session we took every neuron with a valid label in both epochs and asked what fraction of the neurons responsive to the first epoch were also responsive to the second.

The strategy shift for each animal-session was taken from the Bernoulli changepoint model (Fig. 3), a maximally-selected likelihood-ratio changepoint on a zero-one sequence (Hinkley and Hinkley 1970) restricted to decreasing splits at or after Danger onset, with significance assessed by permutation of the press train rather than by the asymptotic null. We took the first rewarded trial after that shift as the choice to continue self-administration despite the shock. For each rewarded lever press, we aligned activity to three events, the onset cue at trial start, the rewarded lever press, and the shock, over a window from 5 s before to 2 s after each event at 10 Hz. Each neuron’s trace was z-scored to its own pre-cue baseline over the 5 s before trial start, with the baseline SD floored at 25% of the session median so that quiet neurons were not divided by near-zero noise. Given that animals contributed different neuron counts, traces were rescaled within animal and population means were taken across animals rather than across pooled neurons, so that no single animal dominated a panel. We classified a neuron as responsive to an event if its peak in the first second after the event was positive and exceeded 1 standard deviation, and its response was transient rather than sustained, with its mean over 0–0.5 s exceeding its mean over 1.5–2 s. Given that jGCaMP8f decays within hundreds of milliseconds (Zhang et al. 2023), this transient criterion restricts the analyses to phasic event-locked responses. Additionally, this primary criterion is deliberately permissive relative to the 2–3 SD cutoffs in common use (Zachry et al. 2024; Beacher et al. 2025), since it serves only to nominate candidate responses that were then gated against a circular-shift null (Kong et al. 2025; Harris 2020); conventional parametric thresholds assume independence of samples, which calcium transients violate (Harris 2020). However, since a responsive group can appear in a panel purely because averaging pulled a few noisy traces above threshold, we gated every group against a per-panel null. For each panel we measured the peak separation between the responsive-neuron mean and the whole-panel mean over the first second after the event, and then compared it to the separation obtained after randomly circular-shifting each neuron’s trace. A group was kept only if its separation beat the 99th percentile of 200 such shifts, otherwise it was returned to the non-responsive group. A group of neurons that met this criterion and survived the circular-shift null is referred to throughout as an ensemble. Moreover, to test whether these ensembles were specific to the shocked take, we ran a parallel first-press analysis on the first five rewarded presses of each session, which fall early during loading before any strategy shift. The five presses were averaged within animal and were classified and gated the same way, using the cue and reward events only since these early presses carry no shock ensemble. Additionally, since averaging five presses can smooth noise into an apparent band, we ran the first-press analysis as a split-half, classifying the group on the odd presses and testing its separation on the held-out even presses, so that the presses used to select the group were independent of those used to test it (Kriegeskorte et al. 2009).

Peak separation was defined as the maximum, over the first second after the event, of the absolute difference between the animal-weighted mean trace of the responsive neurons and the animal-weighted mean trace of the whole panel, in units of the pre-cue baseline SD (Fig. S7A). Its null was generated by independently circular-shifting each neuron’s trace by a random offset, re-deriving the responsive set on the shifted data, and recomputing the same quantity (200 shifts per panel), so that the selection step is applied identically to observed and surrogate data; a group was retained only if its observed separation exceeded the 99th percentile of that null (Fig. S7B–C). For the split-half first-press analysis the responsive set was instead learned on the odd presses and held fixed while both the observed separation and its shift null were computed on the held-out even presses. Response magnitude was the signed peak z-score of each neuron in the first second after its event, and changes in magnitude between epochs or between sessions were tested on the paired per-neuron values with a two-sided Wilcoxon signed-rank test.

Cross-session identity was taken from the same S2C registrations as Fig. 4E. For each adjacent step of the escalation series, 0.2 mA to 0.8 mA and 0.8 mA to Relapse, we took every neuron in the earlier session’s gated shock-responsive ensemble and asked whether it was registered to a neuron in the later session’s gated shock-responsive ensemble. Percentages are reported over all ensemble neurons in the earlier session, so a neuron that failed to register at all counts as turnover rather than being dropped. The bar is the mean of the two step percentages and its error bar the SEM across the two steps. The second bar counts neurons belonging to both the rewarded-lever-press and the shock ensembles within a single session, which was zero in every session.

### Event dominance and response bias of the recorded LHb neurons

We treated the LHb neuronal activity of each rewarded lever press as a point in neuron space (Cunningham and Yu 2014; Kriegeskorte et al. 2009)(Fig. S6), with one axis per neuron, so that the distance between two points is how differently the recorded neurons responded. For every Danger rewarded take we extracted three activity states (press, shock, and control), each a vector holding the per-neuron mean activity over a fixed window. The press state was anchored to the rewarded lever press, the shock state to the shock, and the control state to a pre-cue window preceding trial onset (Fig. S6A). Extraction, baselining, and z-scoring were identical to the trial-aligned analyses above, and thus, every state is expressed in baseline SD. The event dominance index measures which event the recorded neurons respond to more strongly; in the illustration panels of Fig. S6 it is computed from raw condition centroids as described here, and in Fig. 5J from the cross-validated displacements described below (Schneider et al. 2020). Within each animal we took the centroid of each condition’s takes and computed the Euclidean distance from the control centroid to the press centroid and from the control centroid to the shock centroid, dividing each distance by the square root of that animal’s neuron count so displacements are per-neuron RMS values and comparable across animals with different yields. The index is the normalized difference (*d*_shock_ − *d*_press_)/(*d*_shock_ + *d*_press_), bounded between −1 and 1, positive when the shock moves the state further than the press and negative when the press dominates. The signed mean response and spread are computed on the per-neuron mean responses underlying the same states. A mean near zero can hide a set of neurons that is in fact strongly driven, if the drive splits into oppositely signed responders whose contributions cancel (Fig. S6B). We therefore report two numbers per condition. The signed mean response is the mean across neurons of the per-neuron mean responses, after rescaling each animal’s responses by the SD pooled across the three conditions within that animal so conditions share one axis. The spread is the SD of the same per-neuron responses across neurons, expressed relative to the control window’s spread, so a value above one indicates that the event drove the neurons apart beyond its resting variability even where the signed mean sits near zero. Fig. S6C, D illustrates this geometry in a real two- and three-neuron subspace from one animal. In these illustration panels each dot is a pseudo-take, the mean of four takes drawn with replacement from that condition’s real takes (220 dots per cloud), so the cloud radius reflects the uncertainty of the condition mean rather than take-to-take variability, and the dashed ring marks the 90th percentile of each cloud’s distances from its own centroid.

The same three states were estimated with cross-validated statistics so that finite-take noise, which grows as takes become scarce, could not inflate either displacement. Analyses used every rewarded take after trial 15 in the No Shock, 0.2 mA, and 0.8 mA sessions, requiring at least three takes per animal-session for the response bias and the dominance index. Each state was the per-neuron mean over a 2 s snapshot, with the control snapshot ending 0.5 s before the onset cue, and at No Shock, where no shock is delivered, the shock snapshot was placed at the press plus the programmed press-to-shock delay. For the dominance index, each displacement from control was estimated across two disjoint halves of the takes as the dot product of the two half-split mean differences divided by the neuron count, floored at zero and averaged over 51 random splits, so a displacement is credited only where both halves agree on its direction (Walther et al. 2016; Kriegeskorte et al. 2009); the index is the same normalized difference as above, formed from these cross-validated displacements. For the response bias, each event’s separation from control was scored leave-one-take-out with an L2-penalized logistic readout (Pedregosa et al. 2011) (*C* = 0.1, balanced class weights, standardization refit within each fold), taking the difference of held-out decision values between event and control snapshots in pooled-SD units and flooring at zero; the response bias is each event’s percentage of the two separations. Both measures were computed per rat and then averaged, with error bars the bootstrap standard error of the across-rat mean (2,000 resamples; (Efron and Tibshirani 1993)). Because which snapshot is labeled press and which shock is exchangeable under the null, per-session significance was assessed by an exact sign-flip test on the centered per-rat values, whose smallest attainable p is 2/2^*n*^ with *n* rats. The monotone claim across the escalation series was tested with an exact Page trend test across the three sessions on the rats present in all three, which is the test marked on the panels; on Fig. 5K the two brackets are the same test read from the press and the shock series. A Page test was chosen because the claim is ordinal, that shock dominance rises with current, and a trend test that consumes the session ordering accumulates evidence across all three sessions from each rat, which is the only route below the sign-flip floor at these group sizes where an omnibus test such as Friedman’s would discard the ordering and test a different hypothesis.

### Decoding trial outcomes across cue alignments

To ask whether LHb activity predicts an upcoming take or reports one that has already happened, we decoded each anchor trial’s outcome (take vs. miss) from the activity of the recorded neurons in a window around an onset cue, and varied which trial supplied that cue (Quian Quiroga and Panzeri 2009). The current alignment read the anchor trial’s own cue, the previous alignment read the cue of the trial before it, and the next alignment read the cue of the trial after it. Because the next trial’s cue arrives only after the anchor trial’s outcome has been delivered, above-chance decoding in that alignment is retrodictive rather than predictive, and the three alignments together place the outcome information in time. Features were each neuron’s mean and maximum activity within the window, swept across four non-overlapping 2 s windows spanning −4 to +4 s around the cue. The next alignment’s windows were widened by 2 s on each side at the same window centers, since a signal reading back at a delivered outcome may integrate over more time than a forecast can, and holding the centers fixed keeps the window axis aligned across alignments. Windows containing a lever press, whether the trial’s own or a neighbor’s, were retained rather than censored. Retention mostly benefits the current alignment, whose own press can fall inside its window, so it is conservative with respect to the next-versus-current contrast that carries the result. The decoder was an L2-penalized logistic regression with the penalty fixed at *C* = 0.1, with the rare takes up-weighted in the loss rather than undersampled so every trial contributed (Pedregosa et al. 2011). Cross-validation was stratified and repeated over five seeded fold partitions. Each repeat assigned every trial one rank-normalized out-of-fold prediction, the five predictions were averaged into a consensus score per trial, and a single AUROC was computed per animal-session from those consensus scores, which is far less noisy at these trial counts than scoring each repeat and averaging the AUROCs (Fawcett 2006; Forman and Scholz 2010; Varoquaux et al. 2017). Performance was summarized as the area above chance, the trapezoidal integral of AUROC minus 0.5 across the window centers normalized by their span, one value per animal-session per alignment. The primary test was a linear mixed model on these areas with a random intercept for animal and a variance component for animal-session, with two planned contrasts (next vs. current and next vs. previous) corrected by Holm over the pair. All fold partitions, weight initializations, and rank normalizations ran off explicitly seeded generators, so the results are reproducible despite threaded execution.

### Statistical Analyses

All statistical analyses were performed in Python 3.10 with scipy.stats and numpy. Data are presented as mean ± SEM, significance was set at *α* = 0.05, tests were two-sided unless stated otherwise, and exact p-values are reported unless p<0.001. Sex differences over the Days 16-19 stable baseline were tested with independent samples t-tests comparing males (n = 16) and females (n = 11) on total rewarded lever presses, head entries, latency, active lever presses, inactive lever presses, and weight-normalized intake, with Bonferroni adjustment for six comparisons (*α* = 0.0083). Danger-phase analyses used the 27 animals that ran the delayed shock paradigm. Friedman tests were applied to Safe-trial responding (trials 1–15) and to Danger-trial responding (post-trial-15) across the No Shock and shock sessions (Days 19–23 and the Day 30 Relapse). Loading-phase (0 to 12.5 min) and maintenance-phase (12.5 to 180 min) press counts in each shock session were compared with the Days 1–19 baseline by Mann–Whitney U tests. The Danger-trial test was followed by post-hoc pairwise Wilcoxon signed-rank tests, and each shock session was also compared with long-term baseline (Days 1–19 average) by the same test. Inference on the changepoint outputs rested on permutation rather than on parametric models. The maximally-selected likelihood ratio has no asymptotic *χ*^2^ reference because the shift trial is unidentified under the single-rate null, so each detection was calibrated against 2000 permutations of that animal’s own press train. Shift latency is an overdispersed count, with a variance-to-mean ratio of 3.7 to 58.5 across sessions, and a Poisson generalized estimating equation with cluster-robust standard errors returned a 26.7% false-positive rate at a nominal 5% level under a matched null, reflecting the downward bias of the sandwich estimator with few clusters. Sign-flip permutation was used for the paired changepoint contrasts because an exact zero contributes zero regardless of sign and is retained, rather than discarded as a Wilcoxon signed-rank test would. The non-monotonicity test on the escalation series was the Sasabuchi and Lind-Mehlum procedure, whose joint p-value is the larger of the two one-sided boundary tests. For continuity with earlier reporting we also fit a linear mixed-effects model of shift latency on session with a subject random intercept, though its random-effects covariance was singular, so its Holm-corrected pairwise contrasts are treated as a separate family and were not relied upon. High-frequency calls and low-frequency calls were compared across sessions with Friedman tests (n = 8), and total calls per session were compared with Wilcoxon signed-rank tests.

## Data availability

Data supporting the findings of this study are available from the corresponding author upon reasonable request.

## Code availability

The Miniscope Processing Suite (MPS) is available at https://github.com/ariasarch/MPS_1.0.0. Stars2Cells is available at https://github.com/ariasarch/Stars2Cells_GUI. Analysis code is available from the corresponding author upon reasonable request.

## Acknowledgments

Funding for this work and for the authors’ research effort was provided by the National Institute on Drug Abuse (T32DA007278, R01DA052618, and R00DA052571) and a pilot grant from the Puget Sound VA Research and Development Service Line.

## Author contributions

**A.P.-A.** Conceptualization; Methodology; Software; Validation; Formal analysis; Investigation; Data curation; Writing – original draft; Writing – review & editing; Visualization. **S.S.** Formal analysis (machine learning analyses). **J.S.** Investigation (fentanyl self-administration experiments). **J.B.** Formal analysis (pose estimation and kinematic analysis). C.L. Formal analysis (ultrasonic vocalization analysis). **N.B.** Investigation (fentanyl self-administration experiments). **W.N.** Investigation (fentanyl self-administration experiments). **J.N.** Conceptualization; Supervision; Resources; Funding acquisition; Project administration; Writing – review & editing. **K.C.** Conceptualization; Investigation (LHb surgical procedures); Supervision; Resources; Project administration; Writing – review & editing.

## Competing interests

The authors declare no competing interests.

---

**Figure S1.**
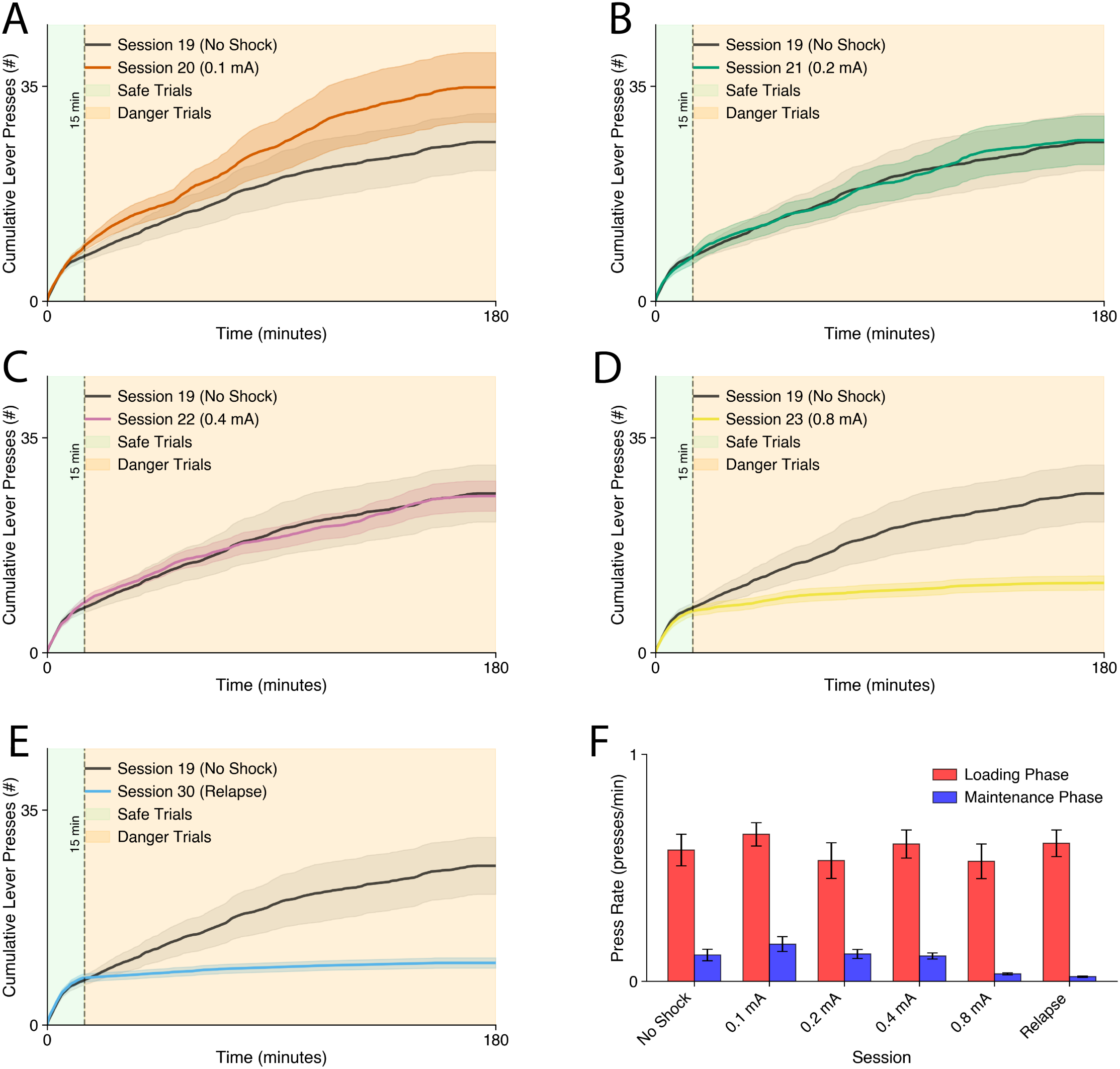
Per-session distributions and phase-resolved press rates underlying shock-induced suppression. (A) Danger-trial responding at 0.1 mA (Day 20) relative to the Day 19 baseline. (B) The same for 0.2 mA (Day 21). (C) The same for 0.4 mA (Day 22). (D) The same for 0.8 mA (Day 23). (E) The same for the Relapse (Day 30, 0.8 mA). (F) Rewarded lever press counts during the loading phase (0 to 12.5 min) and the maintenance phase (12.5 to 180 min) for each shock session, each compared with the Days 1–19 baseline by Mann–Whitney U test. Data are mean ± SEM across animals; n = 27 animals.

**Figure S2.**
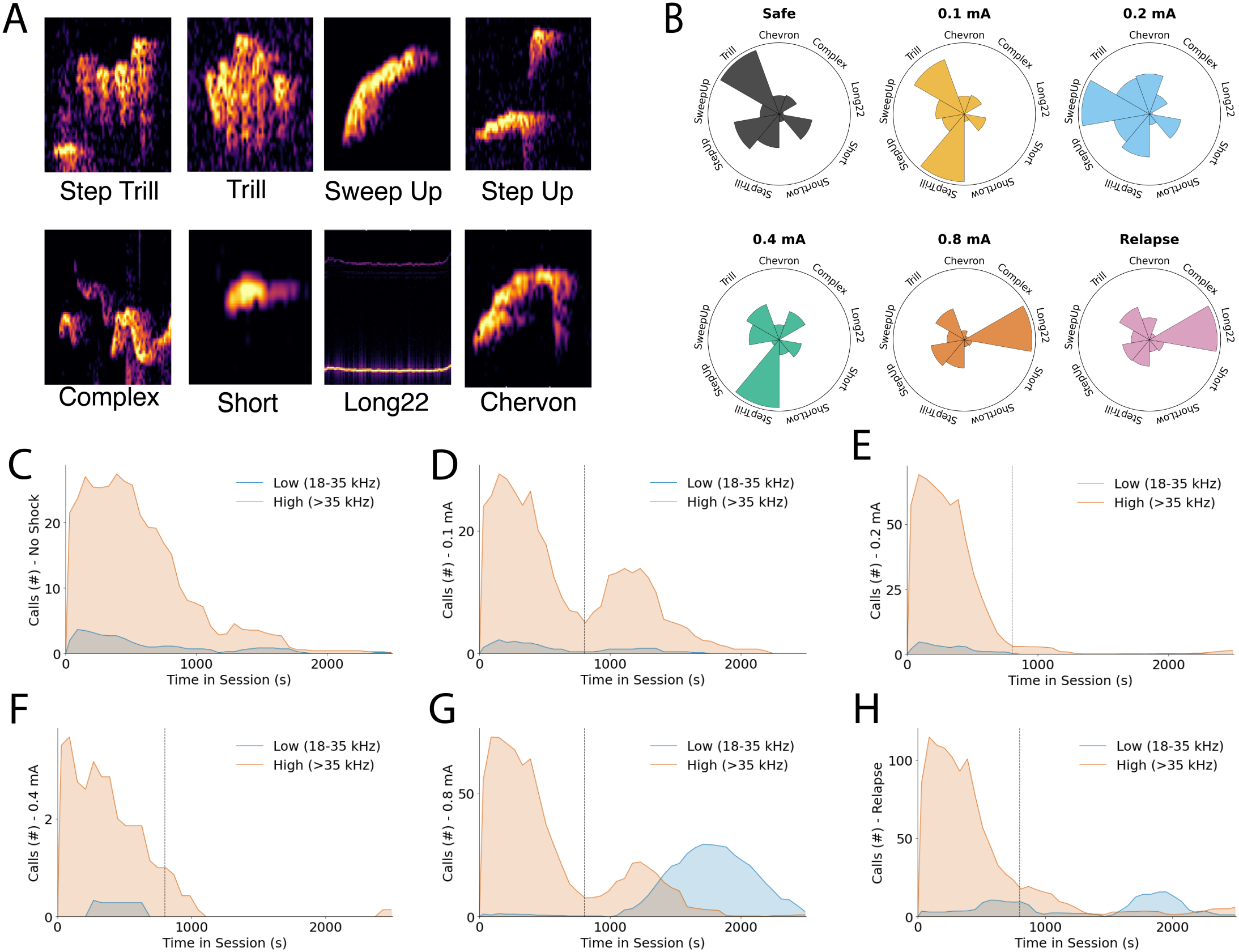
Unsupervised classification of ultrasonic call types and their redistribution across shock intensities. (A) Representative spectrograms of the nine call types identified by DeepSqueak, one example per type (Chevron, Complex, Long22, Short, ShortLow, StepTrill, StepUp, SweepUp, Trill). (B) Rose plots of call type composition at each shock intensity. Each wedge is one call type and wedge length gives the total number of calls of that type, pooled across animals. (C) Temporal distribution of low-frequency (18–35 kHz, blue) and high-frequency (>35 kHz, red) calls across the No Shock session (Day 19). Shading fills each trace to zero and is not an error band. (D) The same for Day 20 (0.1 mA); overall calling was reduced relative to No Shock (45.9±33.2 vs. 80.8±32.4 calls per animal). Black dashed line, approximate Danger onset (800 s). (E) The same for Day 21 (0.2 mA). (F) The same for Day 22 (0.4 mA); calling was suppressed in 8 of 8 animals (3.8±2.9 vs. 80.8±32.4 calls per animal at baseline). (G) The same for Day 23 (0.8 mA). (H) The same for Day 30 (Relapse); low-frequency calls peaked early (17.2 calls per animal, 0–15 min) and again later (37.4 calls per animal, 30–60 min; 2.17× ratio). Total calls per session were compared across sessions by Wilcoxon signed-rank test. High-frequency calls varied modestly across sessions (Friedman *χ*^2^(5) = 14.03, *p* = 0.015) and low-frequency calls showed no omnibus effect (Friedman *χ*^2^(5) = 10.25, *p* = 0.069). n = 8 animals.

**Figure S3.**
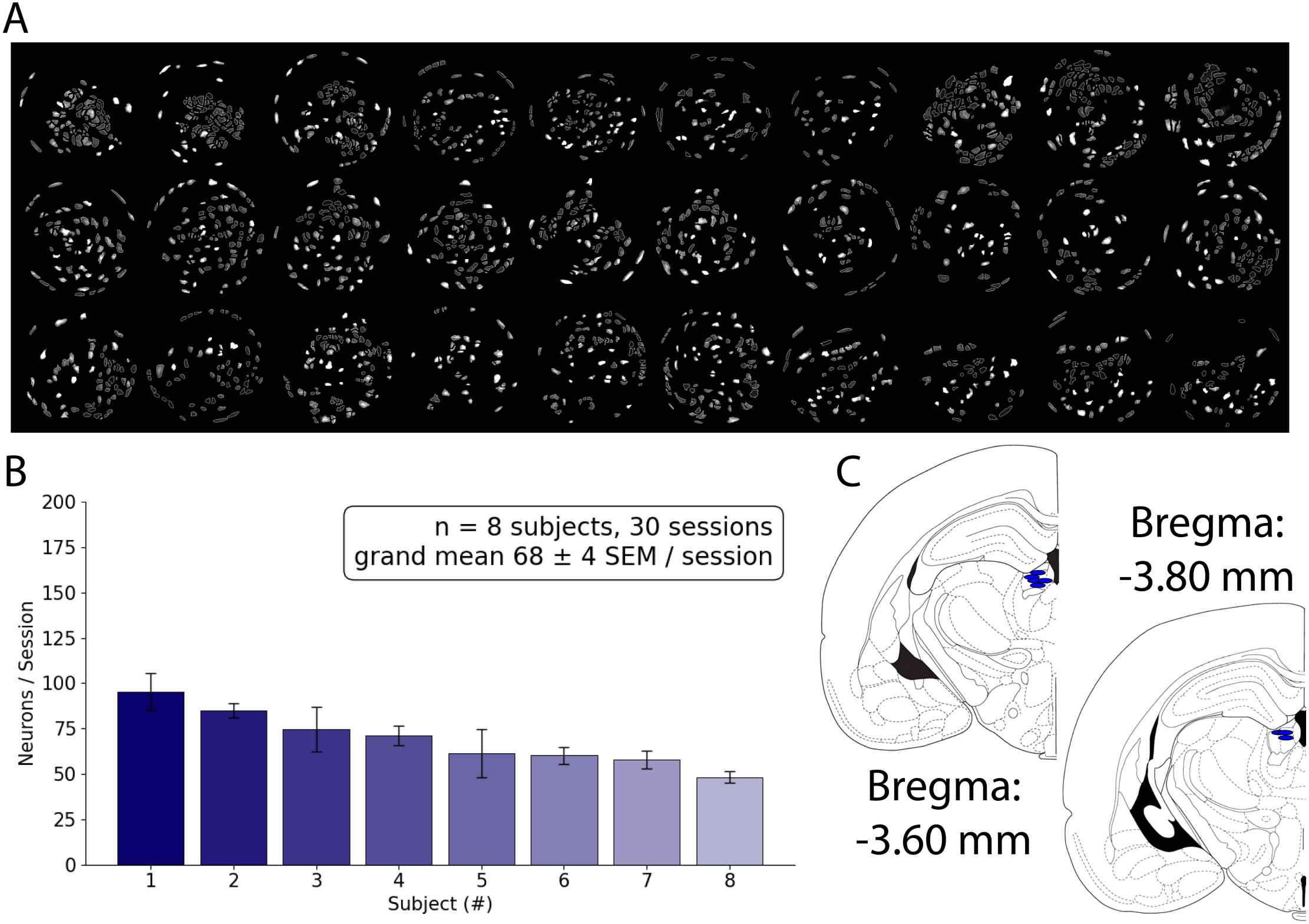
Characterization of the chronic LHb imaging dataset. (A) Contact sheet of MPS-extracted spatial footprint maps (A-maps) for all imaged sessions. Each panel shows the activity-weighted footprint sum (grayscale) with per-cell contours drawn at 30% of each footprint’s peak; panels are ordered by animal and imaging day. n = 30 sessions from 8 animals. (B) Segmented neurons per session, by animal. Bars, mean ± SEM across that animal’s sessions; dots, individual sessions. Count did not vary systematically with session (Spearman *ρ* = −0.28, *p* = 0.14; two-way model count ~ animal + session, session *F*(4,18) = 0.65, *p* = 0.64), and between-animal variance exceeded within-animal variance (ICC(1) = 0.36). MPS detected 3,729 ± 1,189 transient events per session, summed across all segmented neurons. (C) Reconstructed GRIN-lens placements for all 8 animals (colored markers, one per animal) overlaid on a coronal schematic at the level of the lateral habenula (LHb).

**Figure S4.**
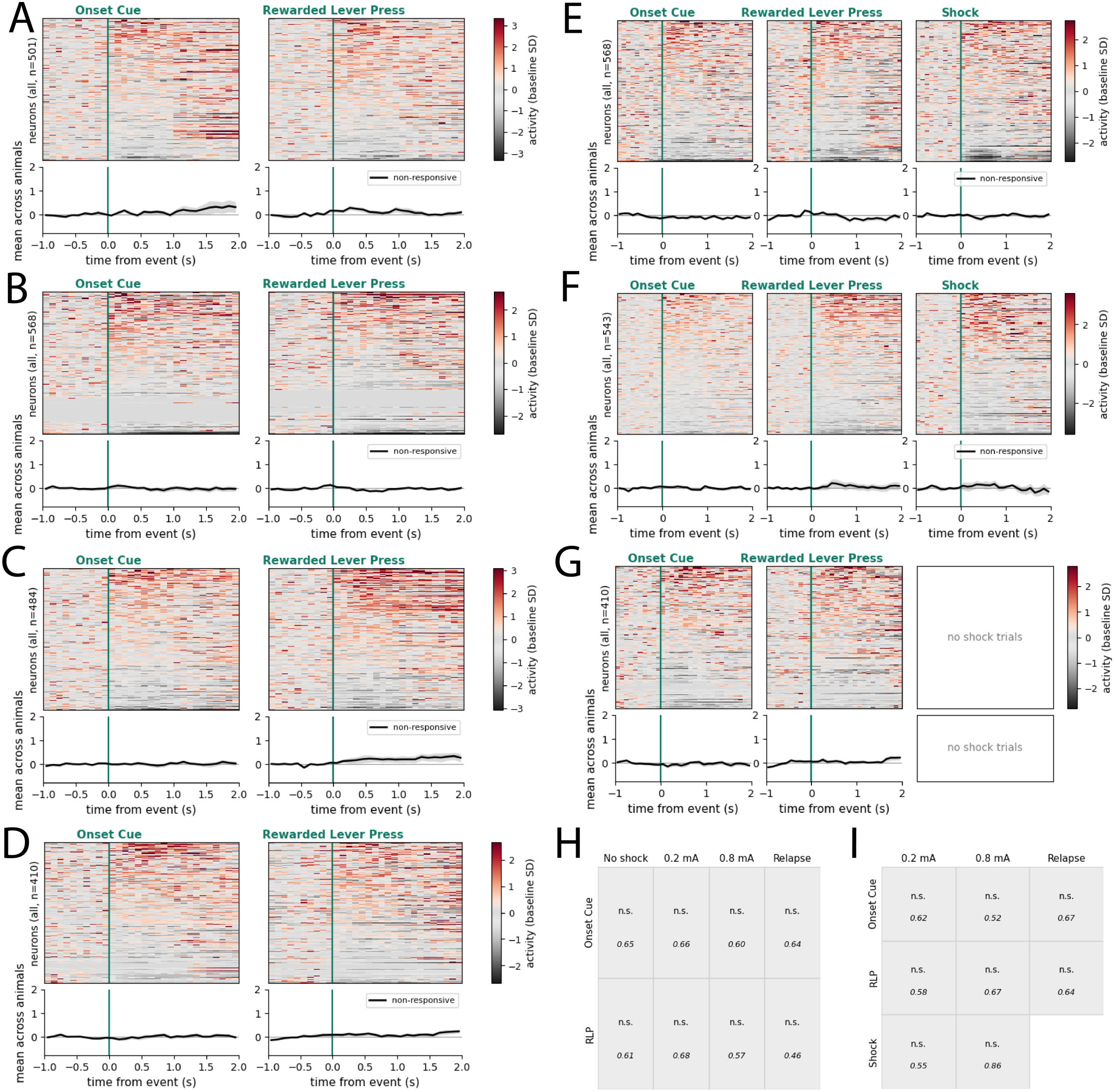
No LHb ensembles are detected on rewarded trials without shock or before the strategy shift. (A) The averaged rewarded presses of the No Shock session, aligned to the onset cue and the rewarded lever press. Each panel shows the per-neuron heatmap (top) and the population mean (bottom); neurons are split into responsive and non-responsive groups, and the green line marks the event. (B) The same for 0.2 mA. (C) The same for 0.8 mA. (D) The same for Relapse. (E) The previous rewarded trials prior to each animal’s strategy shift at 0.2 mA, aligned to the onset cue, the rewarded lever press, and the shock. Each panel shows the per-neuron heatmap (top) and the population mean (bottom); neurons are split into responsive and non-responsive groups, and the green line marks the event. (F) The same for 0.8 mA. (G) The same for Relapse. (H) Summary of ensemble recruitment during the No Shock session and on the rewarded trials during the Safe period. Rows, event epoch (cue, reward, shock); columns, session (No Shock, 0.2 mA, 0.8 mA, Relapse). Each entry gives the percentage of neurons classified responsive to that event, with the peak separation printed beneath it in italic. Outlined, colored entries with a star contained a group that survived that panel’s circular-shift null (200 permutations, *p* < 0.01). Gray entries marked n.s. did not survive. (I) Summary of ensemble recruitment on takes prior to the strategy shift, in the same format as (H). Data are mean ± SEM across animals; n = 8 animals.

**Figure S5.**
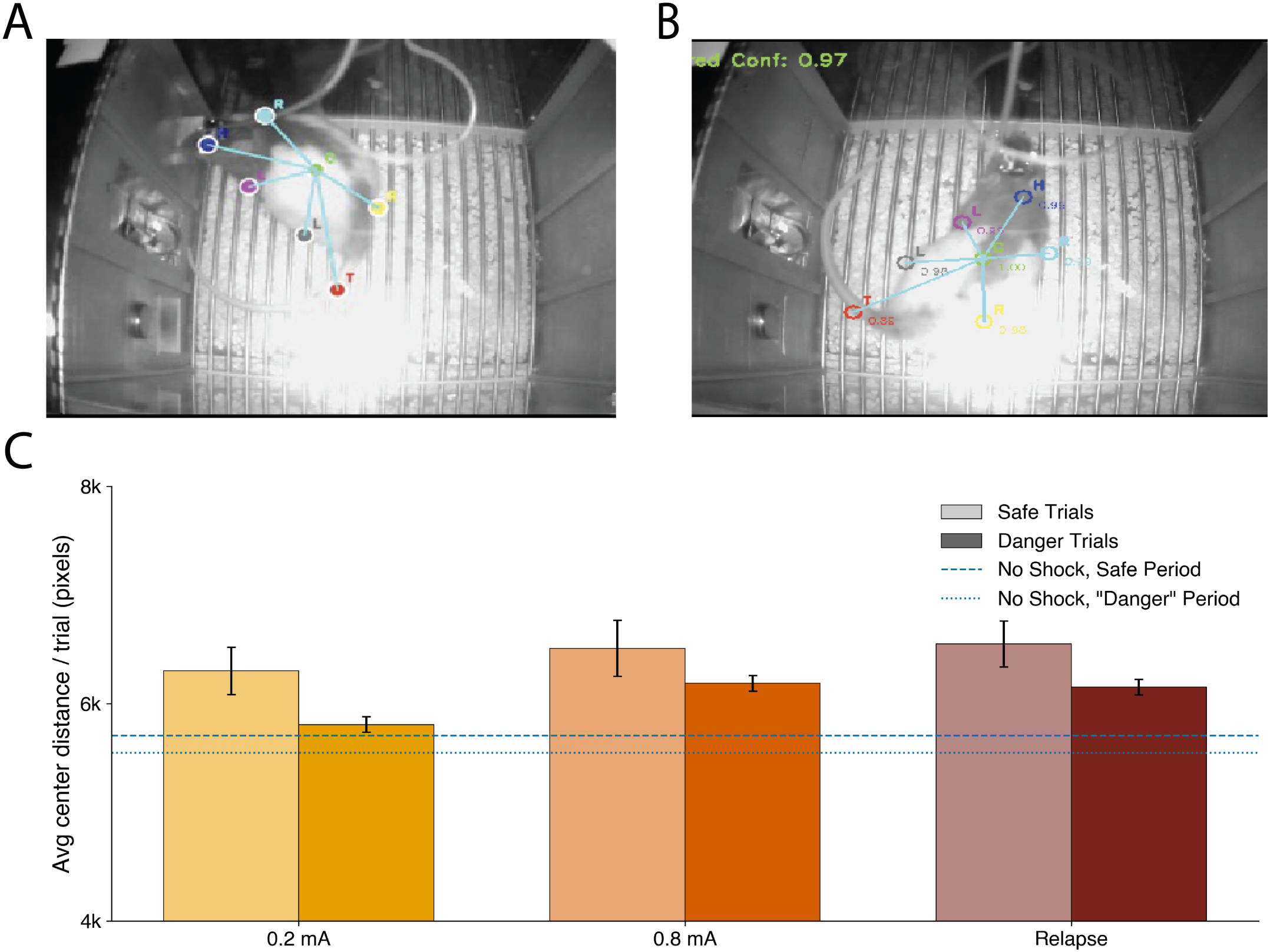
Pose estimation validation and per-trial locomotion across shocked sessions. (A) Example frame with the seven manually labeled anatomical keypoints (head center, body center, tail, and all four paws) used to train the pose estimation model. (B) The same frame with model-predicted keypoints from the trained YOLOv8-pose network. (C) Average per-trial path length of the body-center keypoint (pixels) on Safe trials (lighter bars) and Danger trials (darker bars) at 0.2 mA, 0.8 mA, and Relapse. Blue horizontal lines indicate the No Shock session references, computed from trials 1–15 (dashed) and trials 16 onward (dotted). Data are mean ± SEM across trials.

**Figure S6.**
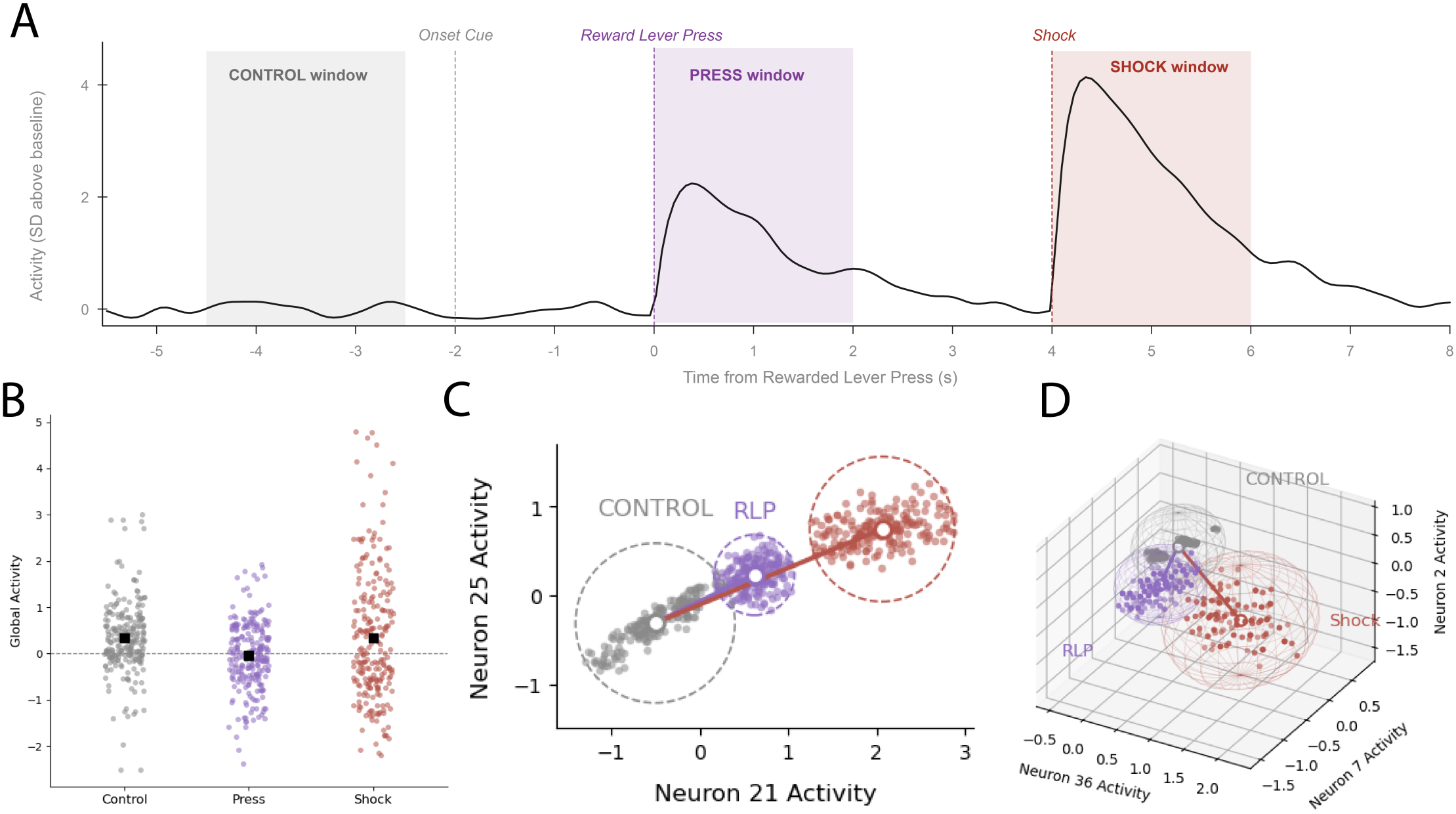
Activity-state geometry of the press and shock responses. (A) Schematic of the three snapshots per take for a given neuron’s response to a single trial. (B) Per-neuron mean responses in the control, press, and shock windows at 0.8 mA, one dot per neuron, rescaled within animal by the SD pooled across the three conditions so all three share one axis; black squares, population mean ± SEM across neurons. The press mean sits near zero while the population splits into oppositely signed responders, the cancellation that motivates reporting spread alongside the signed mean. (C) Activity states in a real two-neuron subspace at 0.8 mA (one animal). Each dot is a pseudo-take, the mean of four takes drawn with replacement from that condition’s real takes (220 dots per cloud), so cloud radius reflects the uncertainty of the condition mean rather than take-to-take variability. Dashed rings mark the 90th percentile of each cloud’s distances from its own centroid, and dots outside their ring are hidden for display only, with centroids and connecting lines computed from all dots. Lines run from the control centroid to the press and shock centroids; the event dominance index compares their lengths. (D) The same in a real three-neuron subspace, for the best-separating neuron triple, in the same format as (C).

**Figure S7.**
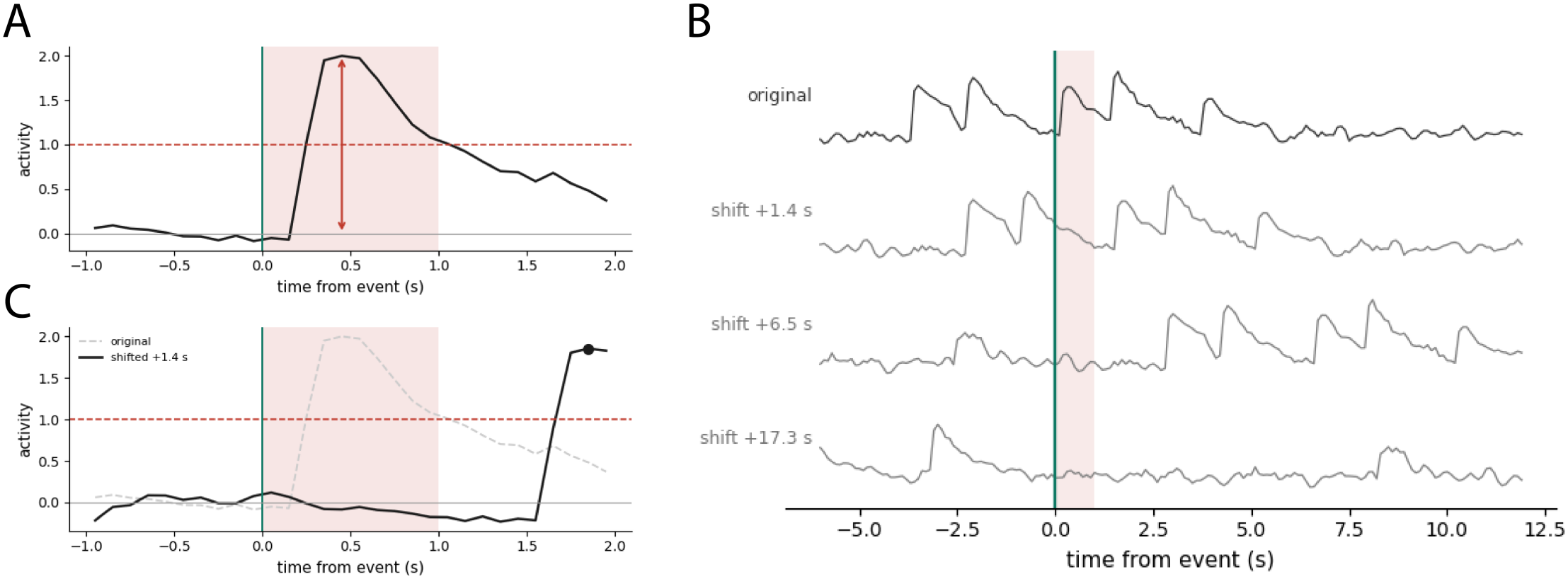
Classification of event-responsive neurons and the circular-shift gate. (A) Each neuron’s trial-averaged, baseline z-scored trace is scored by its peak within the 0–1 s response window after the event (shaded). The red arrow marks the measured peak, and a neuron is classified as responsive when this peak exceeds 1 baseline SD (dashed line). A responsive neuron must additionally show a transient rather than sustained response, with its mean over 0–0.5 s exceeding its mean over 1.5–2 s. (B) The trace is rotated in time by a random lag while the event times stay fixed. This preserves the trace’s autocorrelation and transient statistics but destroys its alignment to the events. Three example lags are shown against the original. (C) The same measurement performed on the shifted trace (solid) no longer yields a peak inside the response window, and its maximum (dot) lands away from the event. Each neuron receives its own random lag, the population is reclassified after every shift, and the separation between the resulting responsive and non-responsive groups is recomputed. Repeating this for 200 shifts builds a null distribution of separation values, and the responsive ensemble is retained only when the observed separation exceeds the 99th percentile of this null. Otherwise the ensemble is dissolved and all neurons in that panel are treated as non-responsive.

**Table S1.** Miniscope Processing Suite (MPS) parameters used for all sessions. Steps follow the MPS pipeline as numbered in Peden-Asarch, Weinstock, et al. (2026). Parameters were held consistent across animals; where MPS supplied an automatic suggestion, the suggested value is listed.

| **Step** | **Module** | **Parameter** | **Value** |
| **Step** | **Module** | **Parameter** | **Value** |
|---|---|---|---|
| 2a | Video loading and line-split screen | Loader; artifact detection | OpenCV; line-splitting frames flagged and removed |
| 2b | Background subtraction and denoising | Static background | Per-pixel minimum projection subtracted |
|  |  | Spatial denoising | Median filter, 7 × 7 kernel |
|  |  | Neuropil removal | White top-hat, disk radius 15 px |
| 2c | Motion correction | Registration | Rigid, FFT normalized cross-correlation, sub-pixel (upsampled DFT) |
| 2d | Erroneous frame detection | Motion outlier threshold | *τ* = 5.0 SD; flagged frames dropped |
| 3a | ROI cropping | Crop geometry | Centered circular crop with manual X/Y offset per recording; ∼60% pixel reduction |
| 3b | NNDSVD initialization | Components |  |
|  |  | Power iterations |  |
|  |  | Sparsity threshold |  |
| 4a–4b | Watershed segmentation | Input | NNDSVD spatial footprints (Step 3b) |
|  |  | Min inter-peak distance | px |
|  |  | Relative threshold |  |
|  |  | Gaussian smoothing | *σ* = 1.0 |
| 4c | Spatial merge | Distance threshold | px |
|  |  | Size-ratio threshold |  |
|  |  | Min / max merged size | / 5000 px |
|  |  | Cross-merge | Enabled |
| 4d | Initial temporal extraction | Region averaging | -component batches; 10,000-frame chunks |
| 4g | Temporal correlation merge | Temporal correlation |  |
|  |  | Spatial overlap |  |
| 5a | Noise estimation | Active-background scaling |  |
| 5b | Validation | Component size filter | –1000 px |
| 6c–6d | Temporal update | Calcium dynamics | AR-2 |
|  |  | Sparse penalty | (noise-weighted L1) |
|  |  | Zero threshold | 6.64 × 10<sup>−4</sup> |
|  |  | Normalization | Enabled |
|  |  | Max iterations | per component |
| 6e | Temporal quality control | Min spike activity | > 1 × 10<sup>−6</sup> |
|  |  | Min temporal variance | > 1 × 10<sup>−6</sup> |
|  |  | Min spatial footprint sum | > 1 × 10<sup>−6</sup> |
| 7a | Dilation-bounded search | Dilation radius; threshold | px; 0.1 |
| 7b | Neighbor discovery | Method | KD-tree over footprint centroids |
| 7c | Growth cap | Max growth *γ* | × original support |
| 7d | Localized regression | Multi-penalty LASSO | penalties, 1 × 10<sup>−6</sup> to 0.01, nonnegative |
|  |  | Penalty suggestion | Min SD 0.185 from 1000 sample frames |
| 7f | Post-update merge | Temporal correlation |  |
|  |  | Spatial overlap |  |
|  |  | Smoothing | *σ* = 1.5 |
|  |  | Size filter | –5000 px |
| 8b | Final temporal update | Model order | *p* = 2 |
|  |  | Sparse penalty |  |
|  |  | Zero threshold | 5 × 10<sup>−4</sup> |
|  |  | Max iterations |  |
| 8c | Final filtering and export | Min size | px |
|  |  | SNR | >2.0 |
|  |  | Spatial-temporal correlation | >0.8 |
|  |  | Export | Zarr, NumPy, JSON, pickle (A, C, S, b, f, metadata) |
| QC | Data Explorer (manual curation) | Exclusion criteria | (1) Vascular morphology (2) Footprint outside field of view (3) Non-stationary baseline with step-wise fluorescence increases |

## Notes

### Competing Interest Statement

The authors have declared no competing interest.

